# STRATA: explicit formulation and efficient solver model construction for genome-scale metabolic modelling

**DOI:** 10.64898/2026.12.03.771225

**Authors:** Denis Joly, Vassily Hatzimanikatis

## Abstract

**Motivation:** Constraint-based metabolic modelling connects biological reconstructions, mathematical optimization problems and solver-specific implementations. How these representations are constructed, modified and reused affects both the persistence of modelling assumptions and computational cost.

**Results:** We introduce STRATA, a Python framework for flux balance analysis (FBA) and thermodynamics-based flux analysis (TFA) that separates the metabolic model, stored optimization problem and solver model. Controlled edits establish which biological and mathematical records persist across these representations. Starting from identical saved formulations, STRATA shortened the jointly measured interface-preparation and solver-construction interval by 4.4–8.7-fold for FBA and 10.9–27.7-fold for TFA relative to the tested optlang route. Across 100 microbial reconstructions, complete analysis runtimes were 24.5–42.2% shorter than the faster tested COBRApy strategy. Lower construction overhead also changed the preferred solver-model reuse strategy under the evaluated workloads.

**Availability and Implementation:** STRATA is implemented in Python and available under the Apache License 2.0 at https://github.com/EPFL-LCSB/stoika. Release v0.2.0 is archived with the reproducibility materials on Zenodo (https://doi.org/10.5281/zenodo.24800068).

**Supplementary Information:** Supplementary methods and results accompany this article.

## 1 Introduction

Genome-scale metabolic reconstructions organize biochemical knowledge about reactions, metabolites, genes and compartments. A medium, reaction bounds and an objective specify the assumptions for a particular biological question ^1^. Flux balance analysis (FBA) calculates reaction rates consistent with steady-state mass balances and flux bounds ^2^; its optimization problem is a linear program (LP). Thermodynamics-based flux analysis (TFA) additionally represents metabolite concentrations, reaction energies and binary variables governing reaction direction, yielding a mixed-integer linear program (MILP) ^3,4^.

We distinguish three representations. The metabolic model θ contains the biological network and condition-specific assumptions. Formulation translates these into a stored optimization problem P, comprising variables, bounds, constraints and an objective. We refer to these constituents as mathematical objects. Solver model construction creates the corresponding representation N in optimization software, using its solver-specific data structures and interfaces. Optimization, or solving, applies the solver’s algorithms to N. Numerical settings, including tolerances and algorithm selection, affect how the problem is solved without changing its mathematical definition.

The representations differ not only in computational role but also in the information they retain. Reaction and gene annotations preserve biological meaning; an additional relationship between fluxes can instead be recorded in P. A solver-specific modification may affect only the current N. Recovering the same objective value therefore does not imply that the underlying biological and mathematical records are identical. We examine where edits are stored, when they are transferred and what persists after reformulation or solver model reconstruction.

COBRApy and pyTFA already support inspecting, editing and saving optimization problems ^4,5^. In their usual model-reading and conversion workflows, mathematical objects created through optlang also populate an attached solver model ^6^. STRATA instead stores P before explicitly constructing N, so the mathematical formulation can be inspected, edited and saved independently of solver construction. Related separations are established in general optimization systems, including JuMP/MathOptInterface, PyOptInterface and linopy ^7–10^; the COBRA Toolbox and COBREXA frameworks offer matrix-based or reusable metabolic constraints ^1,11,12^. STRATA integrates this organization into a Python framework with established FBA/TFA functionality.

This organization matters both when assumptions must be preserved and when solver-model construction contributes substantially to an analysis. Cohorts of microbial reconstructions and ensembles of plausible networks require related optimizations across many models ^13–15^. By contrast, flux variability analysis (FVA) repeatedly optimizes an already constructed solver model, spreading its construction cost across many solves. We therefore assess editing and persistence, construction from identical mathematical inputs and complete analysis of a microbial cohort, with the timing boundaries defined separately for each experiment.

## 2 Methods

### 2.1 Representations and controlled updates

Figure 1 distinguishes model reading, thermodynamic preparation, formulation, solver model construction, optimization and solution retrieval and checking. Given an analysis ϕ, solver interface s and numerical settings ρ, the workflow is:

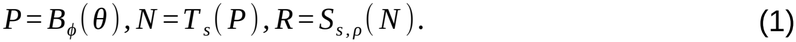

Here *B_ϕ_* formulates P from θ, *T _s_* constructs N and *S_s, ρ_* returns a result R containing the solution status, objective value and variable values. Named variables and constraints retain reaction or metabolite identifiers. The stored P can be inspected, modified and saved before N is constructed. Gurobi was used for the benchmarks ^16^; a CPLEX interface is implemented but was not benchmarked.

**Figure 1.**
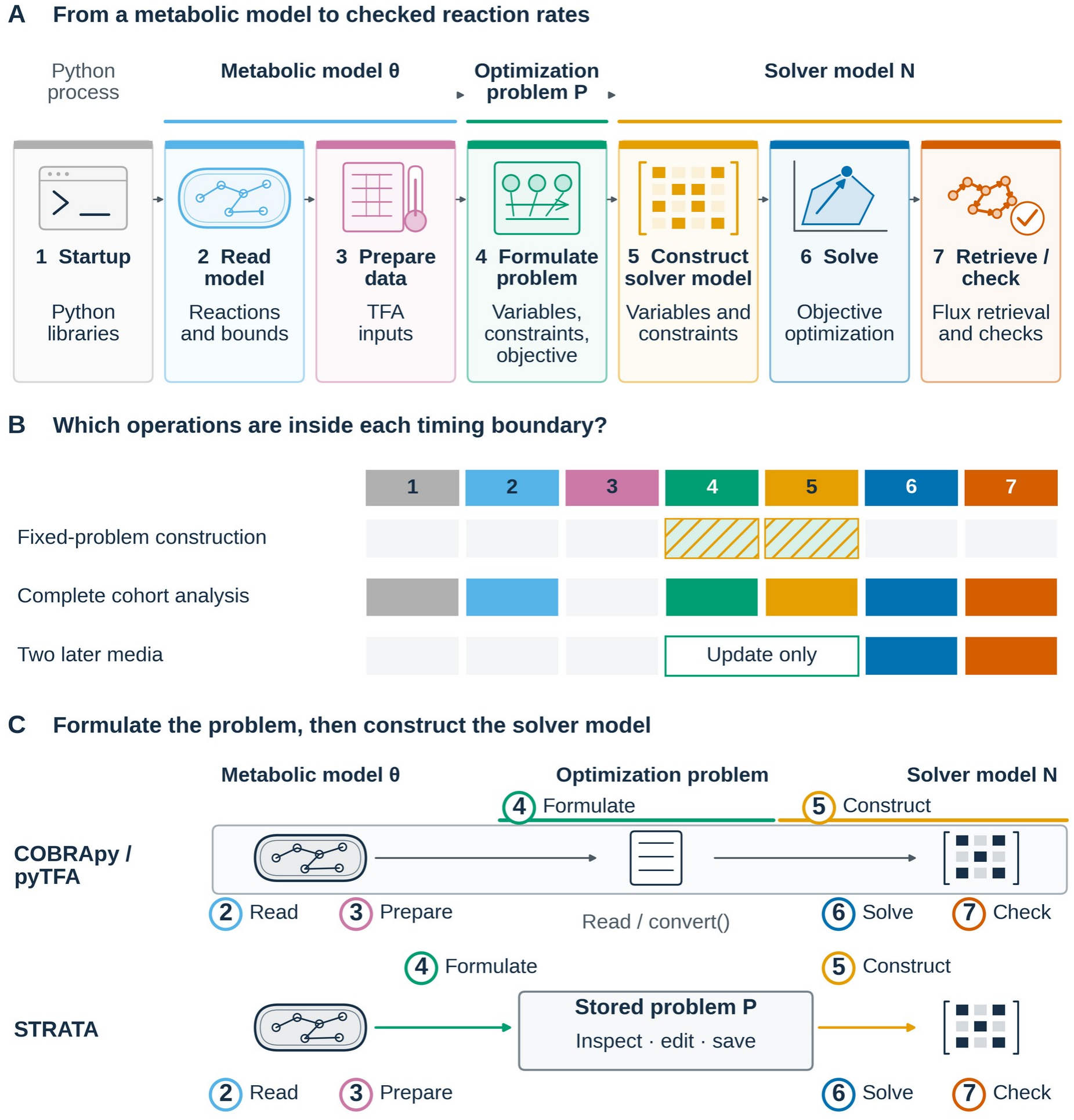
From metabolic model to checked solution. (A) Seven operations and the *θ*/*P*/*N* representations. (B) Timing boundaries: the fixed comparison jointly recreates interface objects and constructs the solver model after original FBA/TFA formulation; complete cohort analysis also includes reading and subsequent operations. Later media are included in first use. (C) Tested workflow differences. STRATA stores *P* before constructing *N*; COBRApy/pyTFA populate attached solver objects through optlang. The diagram does not imply separate timers for every operation or automatic propagation of arbitrary edits. **Alt text:** A workflow diagram distinguishes the biological model θ, stored problem P and solver model N. Formulation and construction are separate operations. The fixed-problem timer covers interface-object recreation and solver construction; the cohort timer covers the complete analysis. STRATA stores P before constructing N, whereas the tested COBRApy/pyTFA route populates an attached solver model through optlang.

Users can read SBML (Systems Biology Markup Language), COBRApy’s JSON text format or MATLAB files, formulate FBA or TFA through ProblemBuilder and construct the solver model through a selected interface. The application programming interface (API) names build_fba_problem and build_problem_from_abstract refer to formulation and solver model construction, respectively; the shared word build does not make those operations equivalent. Supplementary Table S13 summarizes the workflow and representative functions. The checked medium example is retained as Supplementary Listing S1.

Changes that affect the optimization problem must be transferred between the relevant representations. Editing θ may require reformulating P and constructing N, although annotation-only changes need not change the mathematics. An edit recorded in P can be transferred by reconstructing N or applying a supported checked update. Direct changes to N do not automatically modify P or θ. Equally, a newly formulated P does not inherit assumptions recorded only in a previous P.

The checked update compares revised *P* with the problem used to construct *N* before changing that solver model. For Gurobi it accepts existing variable bounds, ordinary linear-constraint bounds and the linear objective, with constraint-matrix coefficients and variable types fixed. For CPLEX it accepts existing variable bounds. Unsupported changes request construction of a new solver model. A separately invoked check reads back numerical settings and compares them with the request; neither check automatically synchronizes arbitrary edits (Supplementary Sections S1.1 and S1.7).

A simple condition illustrates the biological entry point. Limiting glucose uptake to 5 and requiring acetate secretion of at least 2 mmol gDW⁻¹ h⁻¹ are specified as exchange-reaction bounds before formulation. The supplied *E. coli* core example predicts growth of 0.369765 h⁻¹ and acetate secretion of 2 mmol gDW⁻¹ h⁻¹. Such single-reaction requirements need no additional multi-flux constraint.

### 2.2 Established metabolic formulations

STRATA formulates FBA as:

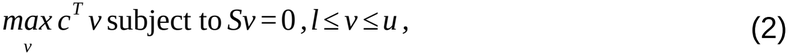

The flux vector v is optimized using objective coefficients c, stoichiometric matrix S and flux bounds l and u. The equality Sv = 0 expresses steady-state metabolite balances. TFA adds bounded standard transformed reaction energies and metabolite concentrations, whose logarithms enter:

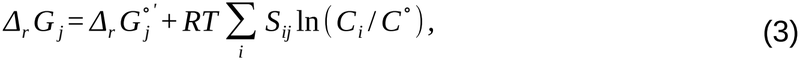

Here R is the gas constant, T is temperature, *S_ij_* is the stoichiometric coefficient of metabolite i in reaction j, *C_i_* is its concentration and *C^∘^* = 1 M. Established big-M or indicator constraints link reaction direction to Gibbs energy ^3,4^. Big-M constraints use a sufficiently large constant to deactivate a restriction in the inactive direction; indicator constraints activate a restriction according to a binary variable. Thermodynamic preparation incorporates specified reference conditions and uncertainty into named constraints. Signed-net and forward/reverse flux representations, thermodynamic details and solver-model dimensions are documented in Supplementary Section S1.1. Net flux may be represented directly or as the difference between nonnegative forward and reverse fluxes. Consequently, both the flux representation and thermodynamic inputs must be recorded when comparing formulations. Named constraints allow changes in input assumptions to be traced to their mathematical consequences; identical growth predictions alone do not establish equivalence between independently prepared thermodynamic formulations.

### 2.3 Fixed-problem comparison

We used iJO1366 ^17^, thermodynamically curated Yeast8.3.4 ^18,19^ and Recon3D ^20,21^, each supplying one FBA LP and one pyTFA-prepared TFA MILP. Each problem was formulated and exported before benchmarking, with all variables, bounds, constraints and objective coefficients. STRATA, the tested optlang route and two direct Gurobi implementations received these identical inputs. We checked the resulting solver inputs before timing. The reconstructions span bacterial, yeast and human metabolism; their reaction, metabolite and stoichiometric-coefficient counts are retained in Supplementary Table S14.

The fixed timer begins with the export already read into memory and ends when *N* is ready to optimize. It jointly measures recreation of interface-level mathematical objects and solver model construction, including final changes needed before optimization. These operations were not independently timed. Startup, metabolic-model reading, thermodynamic preparation, the original *θ*-to-*P* formulation, solving and solution checks are excluded. Eleven timed constructions followed one untimed construction for every route and problem, with rotating route order.

All routes used one Gurobi thread, primal simplex, disabled presolve (automatic problem simplification) and identical numerical settings. Python garbage collection was treated consistently: a common cleanup preceded each timed construction, outside the interval, while cleanup triggered during construction remained inside it. In the clean-session benchmark, STRATA triggered approximately 1.4–1.6 times as many collections as optlang and 3.5–4 times as many as the direct Gurobi routes; additional live Python data could therefore affect relative timings. Returned solutions were checked against every constraint, bound and integrality requirement with a numerical allowance of 10⁻⁶. Complete protocols, direct-interface controls and software versions are given in Supplementary Sections S1.2 and S2.12.

### 2.4 Complete cohort comparison

We selected 100 AGORA2 reconstructions by a fixed rule before measuring outcomes ^15^. Each was analyzed independently in an anoxic Western diet, an anoxic high-fiber diet and a Western diet with oxygen. The collection does not represent an interacting community. Each condition maximized growth, then distinct secretion rates while requiring at least 90% of maximal growth. Requested objective counts of 1, 3, 10 and 30 include growth; missing exchanges, absent growth and identical inputs can reduce the number of new optimizations.

STRATA and COBRApy each used two solver-model reuse strategies. In the individual strategy, one N was constructed and retained for each reconstruction. In the combined strategy, a single, larger optimization problem contained the necessary reactions across reconstructions; bounds selected each reconstruction and disabled reactions absent from it. This combination is computational, not a biological pooling of microbial metabolism. All four framework–strategy combinations could retain intermediate solver calculations, update bounds and objectives, and reuse the answer for an identical input. None required reconstructing N for an ordinary bound change. The combined strategy can reduce initial preparation and construction costs but requires subsequent optimizations on a larger solver model. Complete analysis time captures both effects.

The same Gurobi analysis code applied conditions and objectives, solved and checked every retrieved reaction flux against the original reconstruction. Three repetitions at four requested counts and four strategies gave 48 runs, following 16 short four-model checks. First use measures the complete Python-analysis launch-to-exit interval, including imports, input checks, preparation, reading, formulation, solver model construction, updates, optimization, flux checking and result saving. Later use covers the second and third media within that same interval and is already included in first use. Recorded joint intervals were not decomposed retrospectively.

Runs used one Linux host and one solver thread; repetitions were computational, not biological. Python 3.11, COBRApy 0.29.1, optlang 1.8.3 and Gurobi 12.0.3 were used. The construction and requested-count studies used STRATA 0.1.0a2. Earlier campaigns used separately archived versions and remain distinct, including prepared-solver-file controls whose preparation time was counted (Supplementary Sections S1.12 and S2).

## 3 Results

### 3.1 Faster preparation and construction from identical inputs

Across all six fixed problems, STRATA shortened the jointly measured interval for recreating interface-level mathematical objects and constructing the solver model relative to the tested optlang route: 4.4–8.7-fold for FBA LPs and 10.9–27.7-fold for TFA MILPs (Figure 2). The corresponding median savings were 0.194–1.89 s per LP and 2.58–33.68 s per TFA problem. For Recon3D TFA, the interval was 1.26 s rather than 34.94 s. These gains do not isolate solver construction from interface preparation and do not include the original metabolic formulation. Supplementary Table S15 reports all medians, absolute savings and ratios calculated from unrounded values.

**Figure 2.**
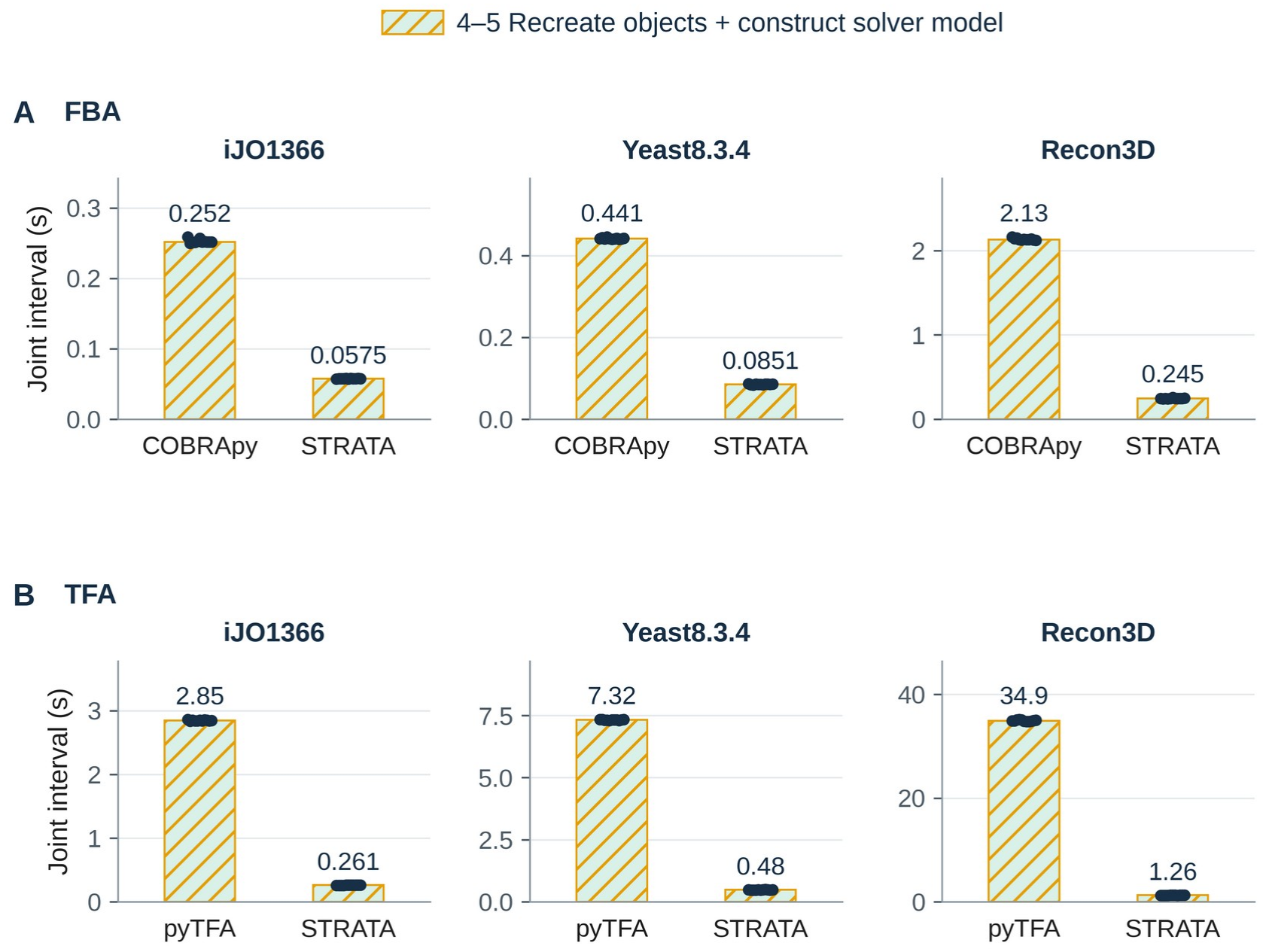
Joint interface preparation and solver model construction from identical inputs. (A) FBA LPs, comparing COBRApy and STRATA. (B) TFA MILPs, comparing pyTFA and STRATA. COBRApy and pyTFA both use optlang as their mathematical-modelling interface. Their labels here denote the matched reconstruction route through optlang; model reading and original metabolic formulation are excluded. Each route receives the same saved optimization-problem coefficients, bounds, variable types and objective and uses Gurobi. Hatching denotes the single joint interval for recreating interface-level mathematical objects and constructing the solver model; the original metabolic formulation is excluded. Bars show medians, points all eleven repetitions and whiskers their range. Each model has its own linear time axis. Direct Gurobi controls are in Supplementary Figure S11. **Alt text:** Six paired bar charts compare COBRApy with STRATA for FBA in the upper row and pyTFA with STRATA for TFA in the lower row, using the same saved problems for iJO1366, Yeast8.3.4 and Recon3D. STRATA has a shorter joint interface-preparation and solver-construction interval in every comparison. Points show eleven repetitions; bars show medians and whiskers the full range. Each reconstruction has a separate time scale.

All four routes produced identical Gurobi variables, bounds, constraints and objectives for each saved problem, returned the same objective values and passed solution checks. No biological or thermodynamic constraints were removed to obtain the gain. Direct Gurobi controls were faster than either framework, showing the remaining cost of their interfaces (Supplementary Figure S11). Gurobi performed the same optimization work; its numerical algorithms were not accelerated.

### 3.2 Preparation cost changes the preferred reuse strategy

All 48 complete cohort runs passed checks against the original models. Statuses and objective values agreed across strategies and shared objectives within 10⁻⁶; alternative optimal flux distributions need not coincide. The largest checked discrepancy was 3.68 × 10⁻¹⁰. Each run executed 298, 613, 1,784 or 5,131 new LP optimizations at the four requested counts. All 93,912 saved flux distributions were subsequently checked. These secretion maxima define a computational workload; they are not measured secretion rates.

STRATA’s faster strategy retained individual solver models throughout the tested range. Its median first-use times at 1, 3, 10 and 30 objectives were 26.95, 31.50, 48.17 and 90.19 s, compared with 35.67, 46.06, 83.38 and 153.04 s for the faster tested COBRApy strategy (Figure 3). This saved 8.72–62.84 s, or 24.5–42.2%. COBRApy’s combined strategy was faster at 1, 3 and 10 objectives, while individual models were faster at 30. The choice therefore depended on both framework and workload. At three objectives, individual STRATA solver models took 31.496 s overall, compared with 41.306 s for STRATA combined, 46.056 s for COBRApy combined and 94.723 s for COBRApy individual (Table 1). The recorded joint reading/formulation/construction interval was 10.119 versus 69.786 s for individual models, and 0.304 versus 2.357 s for combined models. These are joint intervals, not isolated solver construction. A combined problem was cheaper to prepare and construct, but required selecting reconstructions and repeatedly solving a larger problem.

**Figure 3.**
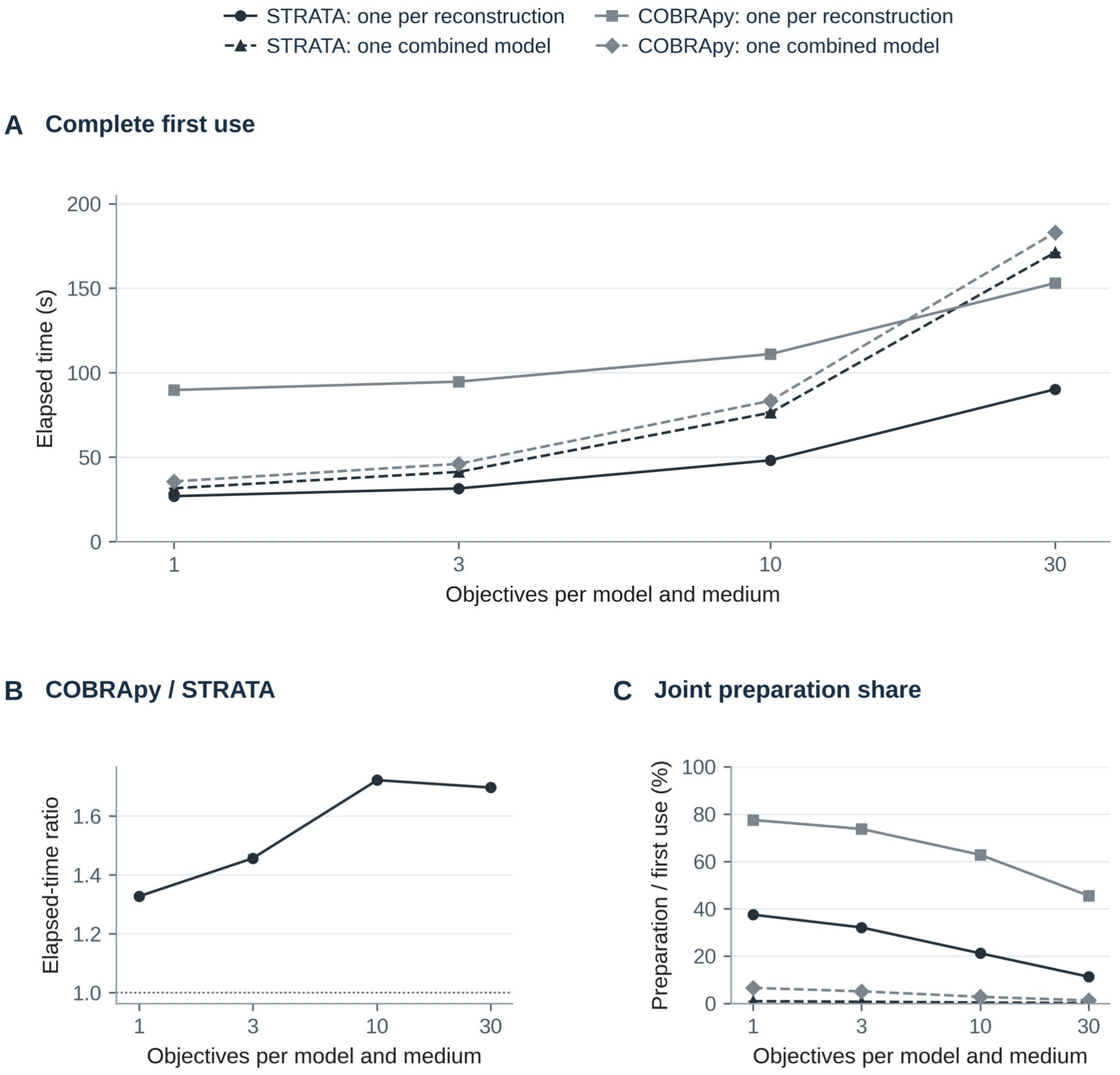
Complete cohort analysis across requested objective counts. (A) Four strategies analyze 100 independent models in three media. (B) Faster strategies selected within each framework by median total time; paired COBRApy/STRATA ratios. (C) The recorded joint reading/formulation/construction interval as a fraction of first use. Medians and minimum–maximum ranges show three technical repetitions. First use includes the entire launch-to-exit analysis; missing exchanges, non-growth and identical-input reuse reduce actual optimization counts. Later media are already included. **Alt text:** Charts compare complete analysis of 100 microbial reconstructions at 1, 3, 10 and 30 requested objectives. STRATA is fastest with a separate solver model per reconstruction throughout. COBRApy is faster with a combined solver model at 1, 3 and 10 objectives and separate models at 30. Additional panels compare the faster strategies and the fraction of runtime spent reading, formulating and constructing models.

**Table 1.**
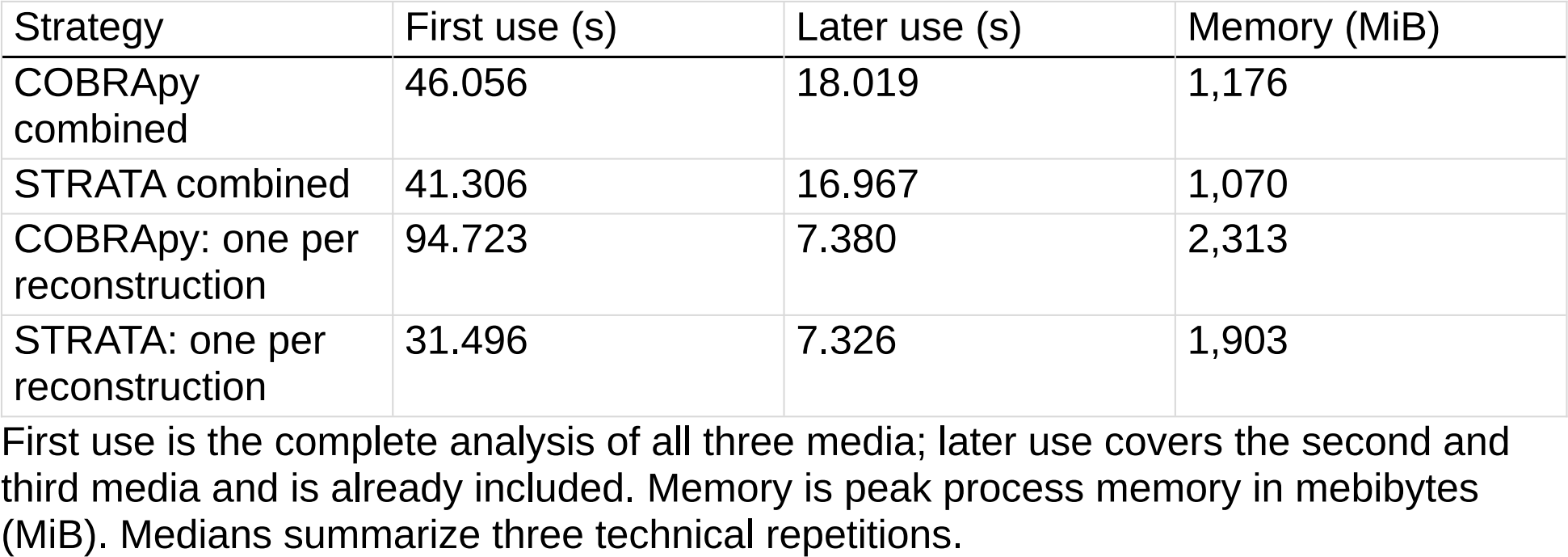
Cohort medians at three objectives per model and medium.

Later-use times for individual models were similar: 7.326 s for STRATA and 7.380 s for COBRApy. They are already included in first use. Individual models also required more memory than combined models. Thus lower preparation/construction cost changed the preferred strategy in this defined cohort, without establishing a universally optimal strategy. Comparing the same combined strategy, STRATA’s total-time reduction was 6.4–11.4%; this differs from selecting each framework’s faster strategy. Supplementary Figures S18 and S19 retain the cohort-workflow diagram and the operation-time/memory decomposition, respectively.

### 3.3 Editing routes retain different records

Restoring glucose-6-phosphate isomerase (PGI) after its removal from the *E. coli* core model through *θ*, *P* or *N* recovered identical FBA mathematics and maximal growth of 0.873922 h⁻¹ (Figure 4). The biological route restored the reaction, annotations and gene association before formulation and solver model construction. The *P* route added its flux variable and two stoichiometric coefficients before constructing *N*; the direct *N* route used Gurobi-specific access. Only the biological route restored annotations and the gene association.

**Figure 4.**
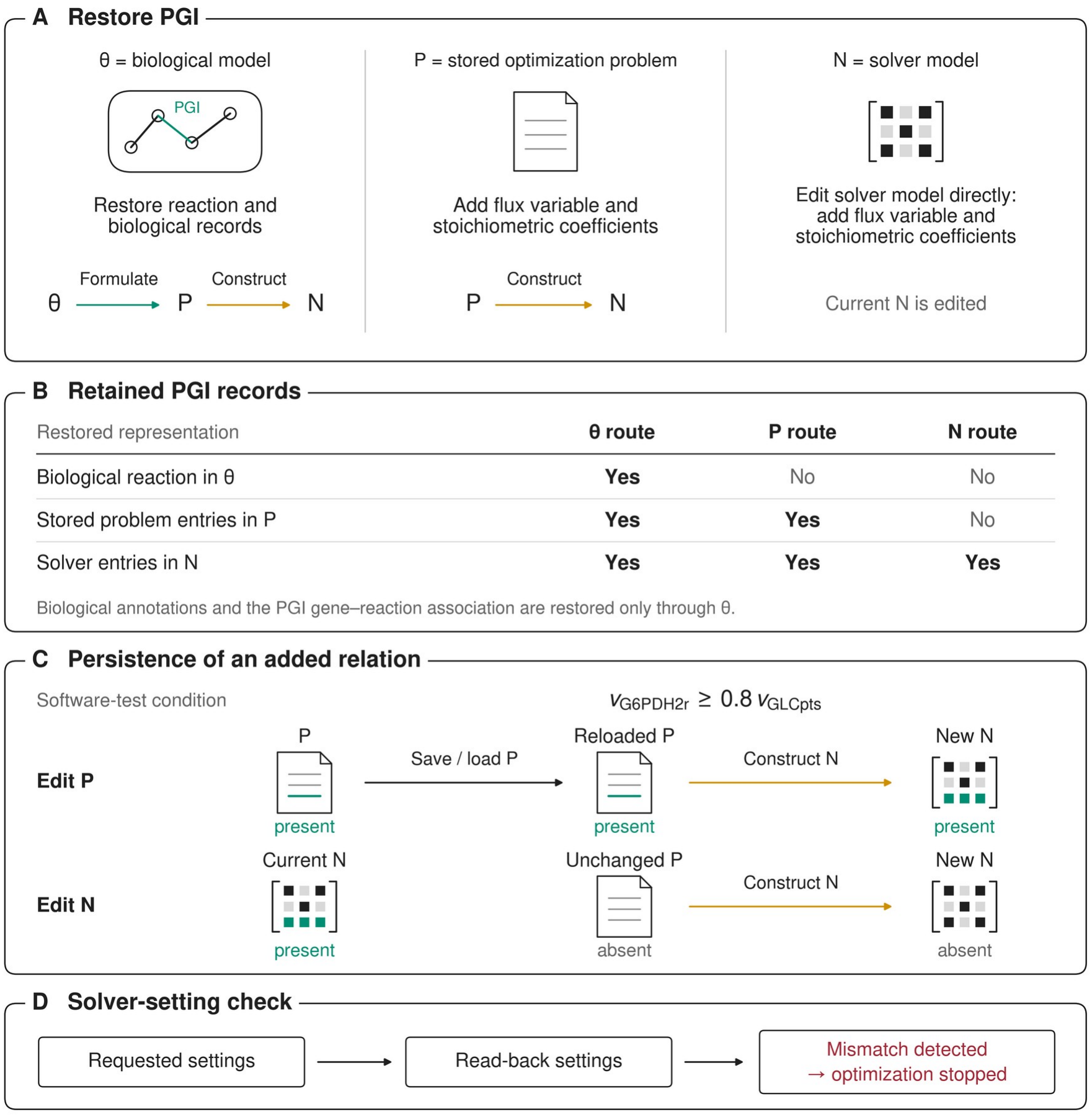
Editing routes preserve different records. (A) PGI is restored through the biological model θ, stored optimization problem P or solver model N. The θ route requires formulation of P and construction of N; the P route adds a flux variable and stoichiometric coefficients before constructing N; the N route edits the solver model directly. (B) The table records where the restored PGI representation is present after these operations, not flux values or automatic synchronization. Across θ/P/N, presence is yes/yes/yes for the θ route, no/yes/yes for the P route and no/no/yes for the N route. Only the θ route restores biological annotations and the PGI gene–reaction association. All routes recover identical FBA mathematics and maximal growth of 0.873922 h⁻¹. (C) Present/absent refers to the added relation v_G6PDH2r_ ≥ 0.8v_GLCpts_. When added to P, it survives saving/loading P and construction of a new N. An N-only edit is absent from unchanged P and from a new N constructed from it; saving N itself can preserve the edit. The coefficient 0.8 is a deliberately chosen software-test condition. (D) An explicitly invoked comparison detects a deliberate solver-setting mismatch and stops before optimization. Controlled Gurobi FBA examples. **Alt text:** Three PGI restoration routes retain records at different levels: biological-model editing restores θ, P and N; stored-problem editing restores P and N; direct solver editing restores N. A separate diagram shows that a relation stored in P survives reconstruction, whereas a solver-only relation does not survive reconstruction from unchanged P. A final panel shows a detected settings mismatch stopping optimization.

In a separate test, we added a relation between oxidative pentose phosphate entry and glucose uptake once to *P*. Saving and loading *P*, then constructing *N*, preserved the relation and constrained optimum. The same edit made only to *N* was absent from a new *N* constructed from unchanged *P*. Its coefficient 0.8 was a controlled software-test input, not a physiological measurement. A saved solver file could preserve an *N*-only experiment; the distinction is where the assumption is recorded.

A separately invoked comparison of requested and read-back solver settings detected a deliberate feasibility-tolerance mismatch and stopped before optimization. The checked-update function also refused a structural addition before changing *N*. These tests demonstrate explicit records and controlled transfers, rather than automatic synchronization or an exclusive ability to add custom constraints. Supplementary Section S1.9 provides all seven checked optimizations and rejection tests. Flux-ratio modelling has established precedents ^22^; additional physiological examples are reported separately (Supplementary Figures S14 and S17). Supplementary Table S16 summarizes the editing responsibilities. A reaction requires both its flux variable and participating stoichiometric coefficients; the PGI test is FBA, whereas a TFA reaction addition would also require its thermodynamic formulation.

## 4 Discussion

STRATA combines established FBA/TFA formulations with separately managed representations of the metabolic model, stored optimization problem and solver model. Controlled edits demonstrate where biological information and mathematical assumptions persist; fixed-problem comparisons quantify reduced interface-preparation and construction overhead. In the microbial cohort, this reduction changed which already-supported solver-model reuse strategy was fastest. The broader contribution is therefore not a new optimization algorithm, but a computational organization that links inspectable modelling assumptions to practical workflow efficiency. Whether it also reduces the effort required to develop new metabolic modelling methods remains to be assessed directly.

Construction savings matter less when many optimizations reuse one *N*. A retained-model bound-change test required 29–44 ms in either framework, without a consistent difference. FVA also qualifies any general speed claim: with additional preprocessing disabled, STRATA was 1.30–1.34 times faster in the single-process comparison. However, its default preprocessing made it 2.6–8.1 times slower than COBRApy with 16 processes across the three tested models. We recommend use_fva_preprocessing=False for parallel FVA (Supplementary Figures S4–S7).

FVA preprocessing examines the stoichiometric network to infer some ranges without separate optimizations. It reduced the iJO1366 solve count from 5,166 to 2,338, but added a matrix calculation on one process before parallel optimization began. Consequently, fewer requested solves did not guarantee a shorter complete analysis. The recommendation concerns this additional STRATA preprocessing, separately from the Gurobi presolve setting used in the fixed benchmark.

The measurements used one host and Gurobi; CPLEX and other solvers were not benchmarked. Six fixed problems do not establish a complexity relationship, and the cohort does not establish the preferred strategy for other model overlaps, objectives or memory budgets. Earlier comparisons using saved solver files, including their preparation time, gave times close to STRATA, but different campaigns and timing boundaries preclude combining their rankings. Model curation, network reduction and method development motivate related uses, yet their comparative implementation effort and human error rates were not measured.

The checks run only when invoked and within documented update limits. Arbitrary direct solver edits are not automatically inspected or propagated. Supporting physiological examples illustrate conditional predictions, without validating the transferred model against their source experiments (Supplementary Figures S14 and S17). Thermodynamic-preparation diagnostics likewise trace changed assumptions without resolving source reference conditions or differences between independently prepared yeast models (Supplementary Figures S8 and S10).

## 5 Conclusions

STRATA separates the metabolic model, stored mathematical optimization problem and solver model while preserving explicit records of biological and mathematical assumptions. Controlled construction and supported updates make transfers between these representations inspectable. Faster preparation and construction also shortened complete cohort analyses and changed the preferred solver-model reuse strategy under the evaluated workloads. Together, these results support the transparent development, comparison and reuse of FBA/TFA formulations.

## Data availability

The source code, checked tutorial examples and benchmark scripts are available at https://github.com/EPFL-LCSB/stoika. Release v0.2.0 is archived on Zenodo with the result records, the six exported optimization problems, the cohort models and records, the historical code states and REPRODUCE.md, which maps each figure and table to its inputs, code state, command and expected outputs ^23^. The reported measurements were taken with earlier code states (STRATA 0.1.0a0 and 0.1.0a2; Supplementary Section S1.2), not with v0.2.0. The software is released under the Apache License 2.0; the authors’ records and documentation in the archive are licensed under CC BY 4.0, and third-party files keep their own licences. Running the solver-based code requires the user’s own Gurobi installation and licence.

## Author contributions

Conceptualization: D.J. and V.H.; methodology: D.J. and V.H.; software: D.J.; formal analysis: D.J.; visualization: D.J.; writing - original draft: D.J.; writing - review and editing: D.J. and V.H.; supervision: V.H.; funding acquisition: V.H.

## Acknowledgements

Denis Joly wrote the initial manuscript and established its structure from the authors’ research. ChatGPT (OpenAI), OpenAI Codex and Anthropic Claude Code assisted with proofreading and revision of author-written text for grammar, clarity and consistency. Codex and Claude Code also assisted with software development under author supervision. AI-assisted scripts supported the specified figure corrections. The authors directed the work, assessed the outputs and retain responsibility for the code and the scientific content and final wording of the manuscript. Further details are provided in Supplementary Section S3.4.

