## Supplementary Information for "STRATA: explicit formulation and efficient solver model construction for genome-scale metabolic modelling"


Denis Joly[1] and Vassily Hatzimanikatis[1,*]

[1]Laboratory of Computational Systems Biotechnology, École Polytechnique Fédérale de Lausanne (EPFL), Station 6, CH-1015 Lausanne, Switzerland.

[*]Correspondence: vassily.hatzimanikatis@epfl.ch.

Denis Joly, ORCID: https://orcid.org/0000-0003-1954-9637.

Vassily Hatzimanikatis, ORCID: https://orcid.org/0000-0001-6432-4694.


This supplement gives the protocols needed to reproduce or assess the measurements in the main text (Section S1) and the supporting results and figures referred to there (Section S2). Additional workflow and benchmark details are given in Section S3. All times are wall-clock seconds on one host; medians are reported with observed ranges, and repetitions are technical, not biological, replicates.

### S1 Supplementary Methods

##### How to read these methods.

The supplementary studies explain what was measured, why each comparison was made and how its numerical results were checked. A *strategy* is a way to construct and reuse solver models. An *analysis run* executes a complete comparison workload; a separate Python process starts with no solver models retained from a previous run. Repetitions of a full comparison on the same workstation measure variation in execution time, rather than biological variation. The historical experiments are reported separately from the new comparison that includes both strategies in both frameworks.

##### Operation names and saved problems.

The elementary operations are defined in Table S13 and main-text Figure 1. Each requested optimization has a specified objective, set of constraints and reaction bounds; in the cohort every objective is maximized, whereas FVA minimizes and maximizes each selected variable. The historical labels *cache* and *union* mean, respectively, one constructed solver model retained per reconstruction and one combined solver model with bounds selecting one reconstruction at a time; the combined model does not represent microbial interactions. Prepared solver files in the cohort are saved mathematical problems in the standard MPS (Mathematical Programming System) file format. An accompanying JSON text file links their variables to the original reactions and reconstructions. They contain neither a saved solution nor the information used to resume a previous optimization (a simplex basis). All four construction routes call Python functions; the term application programming interface (API) refers to these callable functions. Direct Gurobi adds constraints individually or supplies their coefficient matrix in one operation. A *sparse matrix* stores only the coefficients that differ from zero, together with their positions. The same direct construction routines read all tested exported problems; they are not rewritten separately for each biological model.

##### Labels retained in earlier figures.

In the historical artwork, *persistent* also means retaining a constructed solver model for reuse; *workers* are separate analysis processes. *Native* refers to direct access to the solver, and *coordinate retrieval* means reading variable values. *Gibbs rows* are reaction-energy constraints; a *coverage mask* specifies which reactions receive them. *Source checks* test solutions against the original model’s balances, reaction bounds and objective. Flux *encoding* means its mathematical representation. FVA preprocessing identifies redundant minimizations or maximizations, whereas solver presolve simplifies the optimization problem before solving. In the controlled fixed-problem comparison, the original metabolic formulation is outside the reported timer; historical labels for construction denote the intervals specified in each caption.

#### S1.1 Problem representation

This section describes what is stored at each step, so that the editing and comparison experiments below can be interpreted. STRATA separates a metabolic model $\theta$, a mathematical optimization problem $P$ and a solver model $N$:

$$P = B_{\phi}(\theta), N = T_s(P), R = S_{s,\rho}(N), \tag{S1}$$

where $\phi$ selects a formulation, $s$ a solver interface and $\rho$ the solver settings. The metabolic model holds stoichiometry, bounds, objectives, compartments and thermodynamic annotations. The mathematical optimization problem lists named variables, their bounds and allowed values (continuous, integer or binary), linear constraints with lower and upper bounds, and the objective.

In matrix form, variables correspond to columns and constraints to rows; we use these terms when describing matrix dimensions. The representation also supports quadratic objectives, constraints activated by a binary variable (*indicator constraints*) and ordered groups of variables with restrictions on which may be nonzero (*special ordered sets*). For the problems benchmarked here it represents

$$\max_{x} d^T x \text{ subject to } a \le A x \le b, \ell \le x \le u, x_j \in \mathbb{Z} (j \in J), \tag{S2}$$

where $x$ contains flux variables and additional variables such as Gibbs energies and log-concentrations. The matrix $A$ contains the coefficients of all linear constraints, including mass balances; $a$ and $b$ are their lower and upper limits. The vectors $\ell$ and $u$ bound the variables, $d$ contains objective coefficients, and $J$ identifies variables restricted to integer values. Equalities, constraints with one bound and constraints with two bounds use the same stored representation. Conversion to a solver model may represent them differently, so agreement is checked on the resulting solver model rather than inferred from constraint counts. The mathematical optimization problem can be inspected and saved before any solver model is constructed. The present benchmarks cover linear programs (LPs) and mixed-integer linear programs (MILPs) with Gurobi; quadratic objectives, special ordered sets and the CPLEX solver interface are implemented but not evaluated here.

Two content checksums identify the stored information. A checksum is a compact code calculated from specified contents and used to check for changes; file and source-code records use the SHA-256 calculation. The biological checksum covers selected saved biological fields; it does not include temperature, global concentration defaults or the coefficients linking shared uncertainty components to reaction energies, so matching checksums do not establish equality of every scientific input. The mathematical checksum is calculated from variable and constraint records sorted into a fixed order. It ignores construction order but retains names, coefficients, allowed variable values, bounds and objective; an algebraically equivalent problem using different variables has a different checksum. The construction benchmark therefore compares resulting solver models field by field (Section S1.2) instead of relying on checksums alone.

The Gurobi conversion function creates named solver variables, constraints and the objective, then adds indicator constraints or special ordered sets. Recorded names link later edits and retrieved values to the corresponding variables and constraints in the mathematical problem. Constructing a new solver model replaces the previous one. A user can also change an existing solver model directly, including its bounds, objective, constraints and variables. In the release candidate, the checked function for transferring changes from the stored mathematical problem to an existing solver model accepts variable bounds, ordinary and two-sided constraint bounds, and the linear objective. Other changes (names, variable types, coefficients, indicators, special ordered sets or quadratic terms) request reconstruction before the existing solver model is changed. To detect such changes, each construction records a checksum of every constraint after sorting them into a fixed order. Saving this record takes part of the construction time; the construction benchmark did not time this step separately. Constraints added only to the existing solver model are not added to a separately held mathematical problem. The update checks run when sync_from_abstract is invoked; they do not automatically inspect all direct solver edits or propagate changes made only to the biological model. Standard Gibbs-energy variability can be calculated, but writing nonempty intervals back into the biological model is rejected until units, confidence scaling and shared-uncertainty coupling are preserved.

#### Flux representations and thermodynamic constraints.

The flux balance analysis (FBA) problem is $max_v c^T v$ subject to $S v = 0$, $l \le v \le u$. A *signed* representation keeps one variable per reaction. A *split* (compact) representation substitutes $v = f - r$ with nonnegative forward and reverse flux variables: if $l \ge 0$, $f \in [l, u]$ and $r = 0$; if $u \le 0$, $f = 0$ and $r \in [-u, -l]$; otherwise $f \in [0, u]$, $r \in [0, -l]$, so strictly positive biomass or maintenance bounds are preserved. An *explicit-net* representation keeps $v$, $f$ and $r$ with the defining equality $v - f + r = 0$. Thermodynamics-based flux analysis (TFA) adds bounded standard reaction energies and log concentrations, $\Delta_r G_j = \Delta_r G_j^{\circ\prime} + R T \sum_i S_{ij} \ln (C_i / C^{\circ})$, and binary direction variables $y_j^{\pm}$ that allow flux in a direction only if the Gibbs energy has the permitted sign. With $\Delta_r G_j \in [L_j, U_j]$ and a bound crossing zero, the big-$M$ formulation uses the Gibbs-energy bounds to switch the sign restrictions on or off: $\Delta_r G_j + U_j y_j^{+} \le U_j$ and $\Delta_r G_j + L_j y_j^{-} \ge L_j$; STRATA omits a sign constraint when the bound already imposes the sign, and can construct indicator constraints supported by the solver instead. The compact formulation uses two binary direction variables with a constraint excluding their simultaneous use; the explicit-net formulation adds a third “not used” binary variable. These variables enable flux; zero flux does not fix their values uniquely. Recorded solver-model dimensions of these representations are in Table S1 and Figure S1.

**Table S1. Recorded solver-model dimensions of the formulations built by COBRApy and STRATA from the three panel models. Each value was identical across five builds. The STRATA yeast LPs have 17 fewer constraints than COBRApy’s because STRATA omits empty mass-balance constraints. The directionality MILP keeps log-concentration variables that it does not use. Columns denote variables, rows denote constraints, and binaries are variables restricted to zero or one.**

| Model | Formulation | Columns | Rows | Binaries |
| --- | --- | --- | --- | --- |
| iJO1366 | COBRApy LP | 5,166 | 1,805 | 0 |
| | STRATA signed LP | 2,583 | 1,805 | 0 |
| | STRATA split LP | 5,166 | 1,805 | 0 |
| | STRATA directionality MILP | 17,303 | 13,393 | 7,749 |
| | STRATA TFA MILP | 23,339 | 20,144 | 7,749 |
| Yeast8.3.4 | COBRApy LP | 7,938 | 2,670 | 0 |
| | STRATA signed LP | 3,969 | 2,653 | 0 |
| | STRATA split LP | 7,938 | 2,653 | 0 |
| | STRATA directionality MILP | 26,484 | 21,773 | 11,907 |
| | STRATA TFA MILP | 32,848 | 31,032 | 11,907 |
| Recon3D | COBRApy LP | 21,204 | 5,835 | 0 |
| | STRATA signed LP | 10,602 | 5,835 | 0 |
| | STRATA split LP | 21,204 | 5,835 | 0 |
| | STRATA directionality MILP | 69,447 | 54,741 | 31,806 |
| | STRATA TFA MILP | 77,037 | 65,919 | 31,806 |

##### Extensions.

These examples test whether additional modeling assumptions can be stored with the base formulation and retained when a solver model is reconstructed. The three extension examples (Figure S9) are a flux coupling $v_a - k v_b \leq 0$ (in the split encoding $v_a = f_a - r_a$, $v_b = f_b - r_b$); an exclusion cut for one previously obtained combination of binary values, $\acute{y} \in \{0,1\}^p$, with $J_1 = \{j : \acute{y}_j = 1\}$ and $J_0 = \{j : \acute{y}_j = 0\}$ for the excluded assignment $\acute{y}$,

$$\sum_{j \in J_1} y_j - \sum_{j \in J_0} y_j \leq |J_1| - 1, \tag{S3}$$

which excludes only that combination and is satisfied by every other combination of these binary values; and a soft biomass cap $v_{bio} - s \leq h$, $0 \leq s \leq s_{max}$, with objective $max\, c^T v - \lambda s$, $\lambda > 0$. Here $h$ is the biomass cap, $s$ permits a bounded excess over it, and $\lambda$ sets the objective penalty for that excess. STRATA’s cut used the first 60 binary variables of its problem and pyTFA’s cut 60 forward-use variables, each using the solution previously obtained by that framework. The two cuts are therefore separate functional tests rather than one cut on the same binary variables.

#### S1.2 Controlled construction benchmark

This comparison measures the joint interval for recreating interface-level mathematical objects and constructing a solver model after the mathematical coefficients have already been determined. Giving every route the same saved problem removes differences in biological preparation and formulation from this measurement.

##### Models and conditions.

The panel comprised iJO1366 (2,583 reactions, 1,805 metabolites), the curated Yeast8.3.4 distributed with yETFL (3,969 reactions, 2,670 metabolites) and the thermodynamically curated Recon3D distributed with redHUMAN (10,602 reactions, 5,835 metabolites) [1–3]; see also Table S14. These are the metabolic networks of those studies, not their expression-constrained models. Objectives were BIOMASS_Ec_iJO1366_WT_53p95M, r_4041 and biomass. The medium procedure closed uptake on one-metabolite boundary reactions, opened the declared medium components and clamped every reaction bound to $|v| \leq 100$; glucose uptake was limited to $10\, mmol\, gDW^{-1} h^{-1}$ for iJO1366 and Recon3D and to 1 for yeast. The human condition is an adapted RPMI-based medium (an alternative hydroxyproline identifier mapped as an alias; cysteine substituted for absent cystine).

##### Exported problems.

For each model an LP and the pyTFA-derived TFA MILP, including every Gibbs-energy and log-concentration variable and constraint, were exported once to an ordered problem file and reused unchanged by every route. Numbers were stored in a textual form that preserves their numerical values exactly (hexadecimal floating-point strings), together with checksums of the contents and their order. Table S2 lists the six problems. The timed routes therefore receive identical mathematics; the benchmark does not time pyTFA’s or STRATA’s biological preparation.

**Table S2. Dimensions of the six exported problems used by all four construction routes. Rows are constraints; nonzeros count the coefficients that differ from zero in their matrix.**

| Model | Problem | Variables | Rows | Binaries | Nonzeros |
| --- | --- | --- | --- | --- | --- |
| iJO1366 | LP | 5,166 | 1,805 | 0 | 20,366 |
| iJO1366 | TFA MILP | 14,699 | 13,769 | 5,166 | 48,753 |

| Model | Problem | Variables | Rows | Binaries | Nonzeros |
| --- | --- | --- | --- | --- | --- |
| Yeast8.3.4 | LP | 7,938 | 2,670 | 0 | 29,818 |
| Yeast8.3.4 | TFA MILP | 24,784 | 24,090 | 7,938 | 82,736 |
| Recon3D | LP | 21,204 | 5,835 | 0 | 81,552 |
| Recon3D | TFA MILP | 58,558 | 53,871 | 21,204 | 196,394 |

##### Routes.

Four routes rebuilt each exported problem as a Gurobi model, in the file’s variable and constraint order and with every variable and constraint named: *Gurobi per-row*, the historical label for direct gurobipy calls adding one constraint at a time with addLConstr; *Gurobi matrix API*, direct construction from a coefficient matrix, with one addMVar call for all variables and one addMConstr call for their constraints. The latter stores coefficients by constraint in a compressed sparse row matrix assembled from the file. The other routes are *STRATA*, which recreates the stored mathematical objects from the export and constructs the solver model through its implemented Gurobi conversion function; and *optlang*, optlang’s Gurobi interface, which adds variables and constraints and installs coefficients with set_linear_coefficients, the construction procedure used by COBRApy and pyTFA. The two Gurobi routes are direct solver-specific code without any metabolic-modeling layer and serve as the reference for the additional construction time associated with using a framework.

##### Equality check.

After construction, each route’s solver model was compared with that of Gurobi per-row, entry by entry: variable order, names, allowed values and bounds; objective coefficients, maximization/minimization direction and constant; constraint order, inequality/equality direction, right-hand sides and coefficients; special constraints; and solver settings that could change the search. The latter include initial values, suggested variable values, search priorities, variable groups and constraints handled only during the search (start values, hints, branching priorities, partitions and lazy flags). The Gurobi matrix API, STRATA and optlang models matched the Gurobi per-row model with zero differences for all six problems. Tests that deliberately change coefficients, bounds, variable types, objective direction, constraint count or order confirm that the check detects these changes.

##### Timer boundaries.

The joint interface-preparation and solver-model-construction timer covered the complete call to each route within the running Python process, from the file contents already read into Python (with numbers still stored as text) to a completed solver model: number decoding, solver environment and model creation, variables, constraints, objective and the final model update. The original formulation of FBA/TFA from the metabolic model was already complete. Reading the file, process start-up and common imports preceded the timer, and each route first constructed each problem once without timing, so one-time initialization and imports triggered by a route’s first construction call fell outside the timer. Component times (object creation, constraint installation, solver-model update) were recorded over a narrower interval. Each route was then constructed eleven times per problem, with the construction order rotated between repetitions. Python’s garbage collector was handled identically for every route. After the exported problem was loaded, and again after the untimed construction, all surviving objects were collected and frozen (gc.freeze), so that later collections did not traverse the benchmark’s own stored data. A full collection ran immediately before each timed construction, outside the timer. Collections triggered by a construction’s own memory allocations remained inside its time; their number was recorded and was identical in all eleven repetitions of each route and problem. STRATA triggered about 1.4–1.6 times as many collections as optlang and 3.5–3.9 times as many as the two Gurobi routes (counting the youngest-generation collections, which are over 90% of all). In a session holding a large amount of other live Python data, STRATA’s construction time would therefore grow more than that of the other routes; the measurements used a clean session.

##### Solving and extraction.

To test whether the construction route also affected subsequent optimization, each problem received three preliminary solves and a set of optimizations comprising 3 repetitions with rotated order $\times$ 8 target variables $\times$ 2 extrema (minimum and maximum) $\times$ 2 output types, that is 96 endpoint solves per route and problem; an endpoint is one minimum or maximum. The two output types were the objective value alone, and all variable values retrieved and independently checked against the constraints, variable bounds, integer requirements and recomputed objective, all at $10^{-6}$. Gurobi solve time (Gurobi Runtime) and elapsed time were recorded separately. Extraction-only measurements retrieved the complete set of variable values of an already solved model five times per route, without solving.

##### Solver policy.

All routes used the same settings (Table S3): one thread, primal simplex, presolve off, seed 0, numerical focus 1, automatic scaling, LP warm start 1 and feasibility and optimality tolerances of $10^{-7}$; MILPs also used relative and absolute gaps of $10^{-6}$ and $10^{-8}$, integrality tolerance $10^{-9}$ and integrality focus 1. Here simplex is the selected LP algorithm; presolve simplifies the problem before optimization; and a warm start reuses information from a previous optimization. Feasibility and integrality tolerances set the accepted numerical errors in constraints and integer values. Optimality tolerances control when the solver accepts an optimum; MILP gaps limit the allowed difference between its best feasible objective and its remaining bound. The seed fixes the random-number sequence, scaling rescales numerical coefficients, and numerical/integrality focus are solver controls for numerical reliability. Numerical libraries were limited to one computational thread, and the six problems were run one after another.

##### Hardware and software.

The construction benchmark ran on one workstation with two Intel Xeon Gold 6254 processors (72 logical CPUs, 125 GB memory), Ubuntu 22.04 with Linux kernel 6.8.0-87-generic, Python 3.11.15, gurobipy/Gurobi 12.0.3, optlang 1.8.3, NumPy 2.3.3 and SciPy 1.16.2, with the STRATA release candidate (0.1.0a2, an internal version that precedes the public release v0.2.0). Every solve used one solver thread and numerical libraries were limited to one thread; cases ran one at a time, and the recorded system-load indicator (one-minute average of running or waiting processes) was 0.8 at the start and peaked at about 1.95 in the run that also measured solving and extraction. That run used STRATA source-control revision e3db1c10 with additional local code changes not included in that revision. The complete change record and its SHA-256 checksum are retained with the benchmark data and are deposited, with both revisions, in the Zenodo record of release v0.2.0 (https://doi.org/10.5281/zenodo.24800068). The construction times reported here were re-measured on the same workstation and libraries from revision 08e3c157 without local changes, after ten minutes in which the load indicator stayed below 0.5; during these measurements it peaked at 1.69.

The earlier cohort strategy screen and five-block confirmation (Section S1.3) used STRATA 0.1.0a0. The construction benchmark was repeated on the release candidate (0.1.0a2). The historical study varying the number of optimizations and the new four-strategy framework comparison also used the release candidate in separate analysis runs; other historical workflow experiments were not retimed. The retimed values are reported throughout. None of the reported measurements was taken with the released code, v0.2.0 (https://github.com/EPFL-LCSB/stoika), which redraws the figures and recomputes the scripted tables from the recorded measurements. The campaigns used STRATA 0.1.0a0 (the strategy screen and five-block confirmation; revision e3db1c10 with the recorded change records, states B and C in REPRODUCE.md), revision e3db1c10 with its local changes (0.1.0a2; the run that also measured solving and extraction, the study varying the number of optimizations and the four-strategy framework comparison) and revision 08e3c157 (0.1.0a2; the reported construction times). REPRODUCE.md in the Zenodo record gives, for each figure and table, its inputs, code state, command and expected outputs, and states where the records do not store the code state.

**Table S3. Selected solver settings by experiment. A dash marks a setting that does not apply to LPs. Presolve: $-1$ automatic, 0 off. Method: $-1$ automatic, 0 primal simplex, 1 dual simplex.**

| Experiment | Presolve | Method | Feasibility tol. | Integrality tol. |
| --- | --- | --- | --- | --- |
| Construction benchmark, LP | 0 | 0 | $10^{-7}$ | — |
| Construction benchmark, MILP | 0 | 0 | $10^{-7}$ | $10^{-9}$ |
| Cohort (all strategies) | $-1$ | 1 | $10^{-7}$ | — |
| First answer, LP | $-1$ | $-1$ | $10^{-6}$ | — |
| First answer, MILP | 0 | $-1$ | $10^{-6}$ | $10^{-6}$ |
| Variability, LP | 0 | 0 | $10^{-7}$ | — |
| Variability, strict MILP | 0 | 0 | $10^{-7}$ | $10^{-9}$ |
| Variability, loose MILP | $-1$ | 0 | $10^{-6}$ | $10^{-5}$ |

#### S1.3 Microbial cohort

These historical studies test whether constructing separate small models or one larger combined model is more efficient when the same analyses are applied independently to many microbial reconstructions.

##### Models.

The cohort comprised 100 AGORA2 (version 2.01) individual-strain reconstructions read from the deposited MATLAB (MAT) files. Selection preceded any solve: an initial 25 models were kept; 25 were added in rotation across filename-prefix groups ranked by a fixed checksum ordering; and 50 represented distinct remaining prefix groups. These groups are deterministic selection groups, not verified taxonomy. No model was excluded for growth or speed. Each file’s checksum was compared with the deposited record to check that its contents were unchanged. Stoichiometry, bounds, objective and optimization direction were compared between an independent read using the SciPy Python numerical library and the converted model. Acquisition and conversion were not timed.

##### Conditions and queries.

Three conditions used the author-maintained Western and high-fiber individual-model diets under anoxia, and the Western diet with the documented oxygen uptake allowance of

$10\,mmol\,gDW^{-1}h^{-1}$ where an oxygen exchange existed. Exchange lower bounds were closed and listed nutrients reopened; upper bounds, objectives and non-exchange auxiliary allowances were kept. Missing exchanges were recorded, not inserted. Each model and condition received a growth maximization, then maximal acetate and butyrate export at $\geq 90\%$ of that growth optimum (minus $10^{-7}$). Growth $\leq 10^{-6}$ suppressed secretion maximizations. These are maximum possible secretion rates under the stated growth requirement, not predicted secretion rates. Every strategy reused answers for exactly repeated bound vectors and queries, charging lookup cost; the 300 requested model-conditions comprised 298 distinct states per trial.

#### Strategies.

The screen compared eight strategies: STRATA and COBRApy each with a *cache* (one problem per model, kept in memory and edited between conditions), an exact *union* (one problem containing every model’s reactions, with unselected reactions closed by bounds and each model’s bounds and objective substituted), and *rebuild* (a new problem per model and condition); plus two direct-solver strategies that store prepared Gurobi problems on disk and reload them, *prepared solver files, per model* and *prepared solver files, union*. In the combined model, variables were matched by reaction identifier and complete stoichiometry, so distinct biomass variants stayed separate. Prepared solver files held split-flux LPs and reaction-variable mappings without saved bases, solutions or warm starts; reloaded matrices, bounds and objectives were checked. These file-based strategies are available to either framework. The screen ran 25 and 100 models in three paired technical blocks. Four strategies (STRATA cache, COBRApy union, COBRApy cache and prepared Gurobi files per model) were pre-specified for the 100-model historical confirmation (Supplementary Figure S15), which ran five new paired blocks on all 100 models with pre-specified model orders, five condition permutations and partially counterbalanced strategy positions; screen and comparison runs were not pooled.

Each framework read the reconstruction and constructed its Gurobi model; the same analysis script then applied bound and objective changes, solved, retrieved all net fluxes, checked them and stored answers. The cohort therefore compares framework-specific construction and reuse under the same subsequent procedure, rather than the frameworks’ high-level optimize() or analysis functions. All strategies used one thread, dual simplex, automatic presolve, seed 0, LP warm start 2, a 30 s time limit and tolerances of $10^{-7}$, on Linux with Python 3.11.15, COBRApy 0.29.1, optlang 1.8.3 and Gurobi 12.0.3.

#### Timing.

*First-use time* is the elapsed time from starting the analysis process to its exit after the last answer for the three conditions, including loading Python packages, input verification, construction, condition switching, solving, retrieval, checks and output. For prepared Gurobi files it runs from the launch of the preparation process, followed immediately by the analysis process, to the exit of the latter. The internal analysis timer, which starts after package loading and input verification, is a narrower boundary reported separately; the query time with already prepared solver files is a third measurement. Later use of retained models in a running process covers the second and third conditions. In the screen, first use of prepared solver files is the sum of separately timed preparation and analysis runs. Files already retained by the operating system were not cleared before reading, so these are not measurements of reading files from an empty operating-system file cache.

##### Memory.

The 100-model comparison reports the largest amount of physical memory used by each analysis process (peak resident memory, read from Linux /proc/self/status), from start through clean-up and before writing results. For prepared Gurobi files it is the larger of the preparation and query process peaks; memory used by the script launching these processes is excluded. A test in which the launching process used much memory showed that this measure is unaffected by that process (analysis-process peak about 15.2 MiB with either parent), whereas the getrusage maximum used in the screen can include the launching process’s earlier usage. In the screen, 18 analysis processes launched after a resumed run inherited a 1,020.8 MiB floor, so screen peak memory is not reported; the screen was resumed after an interruption, completed trials were retained and the remaining 32 trials ran in their original order.

##### Checks.

In every trial, the solver’s reported outcome and objective had to agree across strategies within $10^{-6}$. Complete flux distributions, reordered independently into the original reconstruction’s reaction order, had to satisfy mass balance, applied bounds, the objective value and the condition-specific growth floor at the same tolerance. Alternative optimal flux distributions need not coincide. Medians, observed ranges and ratios within each repetition of the comparison are descriptive; repetitions on one workstation are not biological or hardware replicates. Background activity was recorded but not eliminated.

##### How operation times are shown.

For the historical cohort breakdown in Supplementary Figure S15, trials are ranked within each strategy by complete first-use time; the third of five is the observed median trial. Its recorded, non-overlapping components are plotted and sum to its actual total. Later-condition times are ranked independently, again using the third trial. Consequently the first-use and later-use stacks can represent different blocks. This is distinct from the component medians in Table S5, which need not add to any observed total. Input reading/condition setup, problem construction/file loading, bound/objective updates with input checks and answer handling, optimization, flux retrieval with checks and other overhead remain separate where the original timers support them. The combined update/check/answer-handling block includes objective and growth-floor changes together with per-answer status and bookkeeping work: the checked-answer interval minus separately recorded optimization elapsed time and flux retrieval/checking is not a measurement of bound/objective changes alone. Unrecorded subdivisions are not estimated. An explicit remainder records elapsed time not assigned to the individually timed operations. Peak resident memory is reported separately, because retained memory and phase peaks are not additive.

#### S1.4 Historical experiment varying the number of optimizations

This earlier study asks how construction contributes to total analysis time as more objectives are optimized for each reconstruction. It used the same 100 AGORA2 models and three conditions as the earlier cohort, but new release-candidate analysis runs and three repetitions of the full comparison. Each analysis requested 1, 3, 10 or 30 distinct optimizations per model-condition, including maximal growth. The 29 secretion objectives were fixed by exchange-reaction identity before solver execution; the first two are acetate and butyrate. The complete ordered endpoint list, alias rules and per-model availability are in the protocol fixed before the experiment. No exchange was inserted. A selected exchange had to involve one metabolite, match uniquely and use the supported secretion direction; all selected objective vectors within a model had to differ.

An unavailable endpoint remained unavailable rather than being replaced by a different reaction or reported as a zero optimum.

As in the earlier cohort, secretion flux was maximized subject to at least 90% of the condition-specific growth optimum, minus $10^{-7}$, and secretion-flux maximizations were skipped when maximal growth was $\leq 10^{-6}$. Each requested count ran all three conditions independently; an analysis with fewer requested objectives did not construct or solve additional optimizations. Reuse of answers for identical bounds and objectives remained enabled in every strategy: 300 requested model-condition states comprised 298 distinct states. Growth and secretion objectives with different coefficient vectors were distinct optimizations. Bounds and information useful for resuming optimization were retained wherever each strategy permits; no artificial rebuilding requirement or repeated identical forced solve was introduced. The four strategies were retained STRATA models, retained COBRApy models, one combined COBRApy model and saved Gurobi files per model. Framework-specific loaders/builders constructed the problems, then the same Gurobi analysis script applied changes, solved, retrieved all net fluxes and checked the complete flux distribution against the original network. The common solver settings, including the single thread, were read back before execution.

All 48 complete analysis runs started separate Python processes. One fixed model/condition order per repetition was shared by all requested counts and strategies; requested-count orders and three rotated strategy positions were fixed before execution. These are exploratory technical repetitions on one workstation. Execution order varied between repetitions, but was not fully balanced; they are not independent hardware or biological replicates. No significance test or unmeasured change in the preferred strategy was inferred. At each requested count, the faster COBRApy strategy was selected once by its median across repetitions; that fixed strategy supplied the three ratios between frameworks within the corresponding repetitions. The ratio of medians and the range of paired ratios were reported separately. Points in the figure are medians of raw observations; intervals are observed min–max, not confidence intervals.

Elapsed analysis time ran from starting the Python process through its exit, including package loading, checks that source code and inputs were unchanged, input reading, construction, condition changes, solving, retrieval and checks of all reaction fluxes, compression and saving of the complete flux distributions, cleanup and final run-information output. A narrower internal timer starts after package loading and unchanged-source checks and excludes final run-information output; it is not substituted for the complete analysis timer. A set of prepared solver files was produced once in a separate process per repetition and reused across the four requested-count analysis runs. Preparation-inclusive first use is the sum of that repetition’s preparation time and the analysis process’s elapsed time, charging preparation once to a standalone workload; it is not one enclosing timer. Prepared-only use is the measured analysis time when the files already exist. The figure’s construction fraction divides measured construction by the complete analysis time for the three retained/combined-model strategies; it does not describe a service that already holds constructed models. Memory is the peak used by the running analysis process. For saved solver files, the larger of the preparation and analysis peaks is used; memory of the script launching these processes is excluded.

Every newly returned flux vector was retained in source reaction order in a compressed results archive and independently checked against mass balance, active bounds, objective value and the condition-specific growth floor, with absolute tolerance $10^{-6}$. Reused flux distributions were checked against each matching set of requested bounds and objective. Solver outcomes, missing objectives and secretion optimizations skipped after non-positive growth had to agree across strategies, the shared initial objectives of different requested counts, and repetitions.

Upper limits imposed by the original reaction bounds were retained and explicitly counted, so large maximum secretion rates are not silently treated as new biological predictions. The protocol, software/input checksums, analysis outputs, timing records and completed independent review remain separate from historical cohort evidence.

#### S1.5 Complete workflows and variability studies

These studies used the three-model panel of Section S1.2 through each framework’s own pipeline (COBRApy or pyTFA versus STRATA), so representation, preparation and analysis code differ between pipelines. They ask how the complete analyses behave in ordinary use, complementing the controlled construction benchmark.

##### First and next answer.

The first-answer timer covered a new Python process from start-up to a checked FBA optimum (five repetitions), with phase timers and an unclassified remainder. COBRApy’s reader also creates its solver model, so its loading and construction phases cannot be separated. The next-answer study started from loaded, solved models and timed one operation: an uptake-bound tightening or replacement of the biomass objective by another reaction, followed by re-optimization, common result extraction and checks (five repetitions). *Persistent* paths changed an existing solver model; *rebuild* paths constructed a new one from the biological model. Recon3D has no bound intervention under the pre-specified selection rule.

##### Variability analysis.

With feasible set $F$, optimum $z^{\star}$ and fraction $\alpha$ ($\alpha = 1$ here), flux variability analysis (FVA) computes

$$L_t = \min_{x \in F_\alpha} g_t^T x, \; U_t = \max_{x \in F_\alpha} g_t^T x, \; F_\alpha = \left\{ x \in F : d^T x \geq \alpha z^{\star} \right\}, \tag{S4}$$

where $g_t$ selects a reaction’s net flux (coefficients $+1$ and $-1$ on its forward and reverse variables). Each endpoint is one minimum or maximum calculated in FVA. LP FVA queried every reaction in both directions (5,166, 7,938 and 21,204 endpoint solves). The integer panels used directionality-only MILPs (directional binaries without Gibbs-energy constraints) on 100 deterministically sampled reactions under a strict and a loose set of solver settings (Table S3). pyTFA was driven through its element-wise variability routine, which does not add a growth-floor constraint matching STRATA’s; these panels therefore compare pipelines, not identical feasible sets. A separate, earlier experiment exported each framework’s problem (the signed LP from STRATA, and the STRATA and pyTFA TFA MILPs), read it back either through optlang or directly with gurobipy (gp.read(), objectives changed through gurobipy; *direct gurobipy (file read)*) and solved endpoints for 400 sampled variables per LP and 60 per MILP, to separate reading the problem from endpoint solving; it does not construct problems constraint by constraint. Build and analysis times were recorded separately; endpoint counts, solver calls and missing results accompany every timing.

##### Preprocessing.

This test asks whether avoiding redundant optimizations saves more time than identifying them costs. Preprocessing is enabled by default in STRATA’s variability function (argument use_fva_preprocessing, default True). It computes a dense null space of the stoichiometric matrix (a basis for steady-state flux vectors) to identify blocked, fixed and proportional fluxes and removes the corresponding endpoint solves; the null-space calculation runs in one process. The cross-framework FVA comparisons in this supplement disabled preprocessing; the default setting was measured separately at one to 16 analysis processes (Section S2.7). Parallel runs used one, two, four, eight and 16 separate analysis processes, two repetitions each.

##### Sequential (dynamic FBA) workload.

This test asks how retaining a solver model compares with reconstructing it when each solution determines the next condition. One uptake limit followed $q(C)=q_{max}C/(0.5+C)$, with $q_{max}=10$ (iJO1366) or 1 (yeast). The implementation updates biomass before substrate, $X_{k+1}=X_k+\Delta t\,\mu_k X_k$ and $C_{k+1}=max\{0,C_k+\Delta t\,v_{uptake,k}X_{k+1}\}$, and stops at substrate below $10^{-9}$ mM, a non-optimal solve or 200 steps. The timer sums initial construction and the per-step windows (bound update, solve and selected reads); numerical integration outside those windows is excluded. COBRApy’s loop returns a full solution object whereas STRATA reads the objective and the uptake flux, so cross-framework times are not compared; the persistent-versus-rebuild contrast is within STRATA. Recon3D is absent under the scenario-selection rule.

##### Numerical checks.

A residual measures the numerical discrepancy from a required constraint. For a returned set of variable values $x$, the largest constraint violation is $max_i max\{0,a_i-(Ax)_i,(Ax)_i-b_i\}$, bound violations are defined analogously and integrality violation is $max_{j\in J}|x_j-round(x_j)|$; the objective is recomputed from $x$. A feasible solution for which the solver has not established optimality and a solver-reported optimum are recorded as different outcomes, and missing endpoints are never treated as zero-width intervals.

#### S1.6 Yeast thermodynamic interventions

These interventions investigate whether specific thermodynamic preparation choices explain the different yeast growth predictions. Independently prepared yeast TFA problems returned zero growth in pyTFA (3,171 Gibbs constraints) and about 0.0991 in STRATA (3,182 Gibbs constraints). Rather than compare execution times for different mathematical problems, we changed one specified preparation choice at a time in each existing problem and recorded every changed constraint.

##### STRATA pKa preprocessing audit.

On the STRATA problem with 3,182 Gibbs constraints, a recomputation from the stored input values first reproduced the original reaction means, then made STRATA’s own legacy ionic-strength adjustment of pKa values consistent with its declared zero-ionic-strength input convention. The intervention was restricted to the STRATA implementation. Uncertainty widths and other preparation fields were kept; total-Gibbs intervals and the dependent deactivation coefficients and constraints were regenerated. The formula consistent with that declared convention passes 109 software tests, including comparison with an independent physical reference; the reference conditions of the source database’s pKa values remain undocumented.

##### Shared uncertainty and selection of thermodynamically constrained reactions.

For the 3,171-constraint pyTFA problem we reconstructed each reaction’s standard energy as $\mu_r+B_{r\cdot}z$, where $z$ collects 270 named group-contribution uncertainty components. Here $\mu_r$ is the mean energy for reaction $r$, and the row $B_{r\cdot}$ contains the coefficients linking these shared components to that reaction’s energy. Using the same components for several reactions links their possible energy changes. The *marginal* variant bounds each reaction independently with halfwidth $1.96\|B_{r\cdot}\|_2$; the *shared* variant keeps those bounds and adds $\Delta_r G^{\circ\prime}=\mu_r+B_{r\cdot}z$ with

$|z_g| \leq 1.96$. This box is neither an eQuilibrator preparation nor a joint 95% confidence region. The membrane-compartment name rule in the released yETFL code [2] was then applied to both variants, removing the selected Gibbs constraints and their dependent coupling constraints while stoichiometry, directional coupling, concentration bounds and surviving coefficients stayed fixed. The rule matches five compartments and 1,463 of 3,969 reactions; it does not reproduce the full expression model.

##### Solving and checks.

Each variant received a 120 s biomass maximization under common strict numerical settings; constraints, bounds, integer requirements and objective were checked at $10^{-8}$, with an additional relative-error check on the haem balance. Positive growth was additionally confirmed by solving an LP at biomass 0.05 with all integer values fixed to the previously obtained values and unused reaction directions closed (at most two 30 s attempts and one 60 s floor query), followed by a second check of the resulting complete solution.

#### S1.7 Controlled checks on solver-model updates

These tests ask whether unsupported changes are refused before an existing solver model is altered, and whether requested solver settings can be checked explicitly. We called the implemented update-checking and parameter-reading functions on existing three-variable test problems. Simplified objects stood in for a solver and recorded whether they were accessed. Sixteen unsupported or invalid edits were paired with an otherwise valid bound change in each of the Gurobi and CPLEX solver interfaces, giving 32 rejection cases. These included variable or constraint renaming, coefficient/variable-type changes, indicator or special-ordered set edits, quadratic objectives, incompatible constraint types, invalid bounds and invalid objectives. We checked that rejection preceded solver access and preserved the construction record.

Six additional cases tested the declared scope of updates: variable bounds, constraint bounds and linear objectives in each solver interface. These checks determine support before accessing the solver; they are not new optimization runs. Four parameter-readback cases tested one matching configuration, two deliberate mismatches and one unreadable required value. Parameter readback requires an explicit helper call; setting a parameter alone is not a readback check.

The focused software test command covered transferring supported edits, registering solver settings, reading parameters and handling specified constraint-construction failures. It reported 117 passed tests and two Gurobi cases excluded, with no solver initialization and no optimization solves. These counts are not added to prior test totals as new distinct coverage. Historical Gurobi update results on the same source-code checksums remain separately recorded; CPLEX updates were not tested with an actual solver. These checks establish the tested software behavior. They do not measure user-error rates, establish automatic reversal of an interrupted change, track every direct solver edit or establish biological validity.

#### S1.8 Worked FBA example with reaction bounds

##### Ordinary reaction bounds.

This example connects the short code listing to familiar medium and secretion constraints and checks that they reach the solver unchanged. The complete example for Listing S1 is examples/strata/medium_bounds.py. It reads the *E. coli* core JSON reconstruction supplied with the repository, sets the glucose exchange lower bound to $-5$ and the acetate exchange lower bound to 2, then formulates FBA and constructs a Gurobi model. No additional constraint is added. The script predicts growth 0.3697654019 $h^{-1}$, glucose flux $-5$ and acetate flux 2, in $mmol\,gDW^{-1}h^{-1}$. The independent checker verifies that both biological bounds propagate into the mathematical problem and checks all 95 returned reaction fluxes against the 72 source mass balances, applicable reaction bounds and source biomass objective. The largest mass-balance error is $1.21 \times 10^{-13}$, below the $10^{-7}$ checking tolerance. This single solve is separate from the flux-ratio example.

#### S1.9 Controlled tests of explicit editing routes

These tests compare where reaction additions and extra constraints are recorded, and what is retained when the solver model is reconstructed. The checked script is:

scripts/strata/pi_revision_v9/run_edit_routes.py

It separately tests edits to the biological model $\theta$, mathematical problem $P$ and Gurobi model $N$. These are small FBA software tests, not thermodynamic reaction-addition or comparative usability experiments. The *E. coli* core reconstruction supplied with the repository contains 95 reactions, 72 mass balances and 360 stoichiometric coefficients. We removed its original PGI reaction in memory, leaving 94 flux variables. The biological route restored the original reaction, bounds, annotations and gene association b4025, then formulated a new $P$ and constructed $N$. The mathematical route instead added the signed flux variable PGI, with bounds $[-1000, 1000]$, and its coefficients $-1$ in stoich_g6p_c and $+1$ in stoich_f6p_c, before constructing $N$. It did not restore PGI in $\theta$. The advanced solver-only route used the solver interface’s variable-addition method and Gurobi’s coefficient-editing method by accessing the underlying solver object through an internal attribute; both $\theta$ and $P$ retained the deletion. This last route requires Gurobi-specific calls and lies outside the changes accepted by STRATA’s checked-update function. All three restorations reproduced the original FBA mathematics and maximal growth of 0.8739215070 $h^{-1}$. Adding a TFA reaction would also require its thermodynamic preparation and complete thermodynamic formulation; adding one flux variable and two coefficients is not a TFA recipe.

A separate persistence test limited glucose uptake to 5 and selected $v_{G6PDH2r} - 0.8\,v_{GLCpts} \geq 0$ as a controlled software-test input, not a measured physiological relation. Adding this constraint only to $P$ and requesting a restricted update was rejected; the checksum of the solver model’s mathematics was unchanged before and after the rejected request. Constructing $N$ from the augmented $P$ applied the constraint without a second manual addition to $N$. The saved $P$ was restored from a trusted local Python object file (pickle) and used to construct another $N$; the mathematical content and constrained optimum were retained. This tests saving and reloading with the same software version, rather than interchange across software versions. In a separate control, adding the constraint only to $N$ changed that solver model, but constructing another $N$ from unchanged $P$ omitted it. MPS files exported from Gurobi retain the solver-only experiments. The three constrained solves gave growth 0.4113165245 $h^{-1}$; reconstruction from unchanged $P$ gave 0.4155977751 $h^{-1}$. Together with the three PGI restorations, these four persistence solves give seven Gurobi LP optimizations.

All seven solves explicitly read back one thread, primal simplex, disabled presolve, seed zero and feasibility/optimality tolerances $10^{-8}$ before optimization. An additional controlled check changed the current solver feasibility tolerance to $10^{-6}$ and explicitly invoked attest_solver_profile; the mismatch raised an exception before any optimization, and restoring $10^{-8}$ passed the check. The structural and parameter rejections require an explicit checking call on deliberately changed inputs. They do not imply automatic tracking of biological changes, arbitrary direct solver edits or every disagreement between stored and solver problems. Unsupported structural changes require reconstruction; current Gurobi checked updates support specified fixed-structure bounds and linear objectives. CPLEX was not executed here; its function for constructing a solver model from the stored mathematical problem does not accept Gurobi’s optional configuration argument, so these calls are not presented as interchangeable between solver interfaces.

Each solution was checked against all 95 source reaction fluxes, all 72 source mass balances, applicable source bounds, the declared constraints and the current objective at tolerance $10^{-7}$. During execution, solver variables, bounds, linear coefficients and objective were read back and compared with the intended mathematical problem. The separate saved-output review recomputed the flux checks and inspected the two MPS files exported from Gurobi; the largest numerical error was $3.70 \times 10^{-13}$. Full outputs and source checksums are recorded here:

results/strata/pi_revision_v9/edit_routes/edit_routes_report.json

The independent recomputation is recorded here:

results/strata/pi_revision_v9/edit_routes_independent_review.json

These tests establish the stated editing and checking behavior, not a comparative error rate or numerical robustness score.

#### S1.10 Transfer of a published flux interval

This complementary example asks how a published intracellular-flux relation can be added to a stored FBA problem and how it changes feasible flux ranges. The protocol was fixed on 22 October 2026 before execution on 26 October 2026. Its record is:

results/strata/pi_revision_v9/physiology_protocol.json

The analysis script requires unchanged protocol, input and implementation checksums:

scripts/strata/pi_revision_v9/run_physiology.py

The source-value record is:

results/strata/pi_revision_v9/physiology_sources.json

The aerobic wild-type batch column of Supplementary Table II in [4] reports oxidative PPP entry as $29.5 \pm 1.3$ per 100 units of glucose uptake. The source normalizes rates to glucose uptake and identifies the reported uncertainty as a standard deviation. We selected the normalized mean $\pm$ one-SD interval $[0.282, 0.308]$ before inspecting simulation results. It is a chosen input interval, not a 95% confidence interval, joint uncertainty region or robust-optimization guarantee.

The source reaction maps to core-model G6PDH2r, followed by PGL; its denominator maps to positive glucose import GLCpts. Both inequalities were added to $P$ before constructing any solver model:

$$v_{G6PDH2r} - 0.282\, v_{GLCpts} \geq 0, v_{G6PDH2r} - 0.308\, v_{GLCpts} \leq 0. \tag{S5}$$

Glucose exchange was fixed at $-7.6$ in both bounds, using the separate wild-type BW25113 mean in Table 2 of [5]. Its reported uncertainty of $\pm 0.2$ was not propagated. All other source bounds, including oxygen availability, were retained. The extracellular glucose balance therefore fixes $v_{GLCpts} = 7.6 > 0$; in this specific case, the ratio inequalities are equivalently the absolute bounds $2.1432 \leq v_{G6PDH2r} \leq 2.3408$, in $mmol\,gDW^{-1}h^{-1}$. The example does not depend on a capability unavailable in COBRApy/optlang or direct solver functions.

The curated 2007 column is labelled 0.6 $h^{-1}$, whereas the original 2005 wild-type summary reports growth $0.65 \pm 0.01\ h^{-1}$ and glucose uptake $7.6 \pm 0.2$. These summaries have not been established as paired replicates. The growth measurement is contextual, not an imposed target or a fitted validation value. The source also reports a nonzero Entner–Doudoroff flux, a route absent from this core model. We therefore transfer only the selected PPP-entry relation rather than reconstruct the experimental flux distribution or full medium. Core biomass, maintenance and cofactor pathways may differ from the source strain and inference model. The normalized entry flux is not interpreted as a literal carbon partition under recycling.

We maximized the unchanged biomass objective in the baseline and interval-constrained problems, obtaining 0.6539261157 and 0.6514198718 $h^{-1}$, respectively. Both constraint sets then used the same growth lower bound, $0.9$ times the smaller modeled maximum: 0.586277884647835 $h^{-1}$. The three outputs fixed in the protocol were acetate secretion (EX_ac_e), oxygen import ($-v_{EX\_o2\_e}$), and net transhydrogenase NADPH production ($v_{THD2} - v_{NADTRHD}$); the source NADPH coefficients are $+1$ and $-1$ for these two transhydrogenases. For each constraint set, we copied $P$, added the common growth-floor constraint and constructed $N$ once. Each output was minimized and maximized by changing only $P$’s linear objective and explicitly applying Gurobi’s supported checked update. All 12 prespecified minima and maxima were retained, including unchanged bounds. Each FVA minimum or maximum was calculated separately at the same absolute minimum growth rate; different extrema need not occur in one flux distribution, and the ranges are not probability intervals.

The example used four populated Gurobi model constructions, two growth optimizations and 12 FVA optimizations, with 12 objective-update calls. All 14 Gurobi solves checked the effective values of the same settings: one thread, primal simplex, presolve disabled, seed zero and $10^{-8}$ feasibility and optimality tolerances used above. Two additional growth LPs were translated locally to the HiGHS LP solver, called through SciPy, as independent references, giving 16 LP solutions in total. These local reference calculations are not an implemented STRATA HiGHS solver interface or a portability claim; their one-thread option was forwarded but not read back.

All 16 complete flux vectors were independently rechecked against the 95 source reaction bounds with the stated glucose override, 72 source balances, applicable PPP interval, applicable growth floor and current objective at tolerance $10^{-7}$. The saved reference problem and the coefficients, bounds and objective read back from Gurobi were also checked for each Gurobi solve, together with all six effective parameter values. The largest numerical error was $5.12 \times 10^{-13}$. Both independent growth references agreed with the Gurobi optima, and all reported interval-constrained FVA ranges were nested within baseline ranges at the shared floor. The complete outputs are recorded here:

results/strata/pi_revision_v9/physiology/physiology_report.json

The independent review is recorded here:

results/strata/pi_revision_v9/physiology_independent_review.json

This example illustrates the conditional effect of transferring a published constraint into the exposed formulation. It does not establish improved physiological accuracy, experimental validation, comparative usability or a numerical robustness score.

#### S1.11 Respiratory-capacity sensitivity analysis

This example asks how a published oxygen-utilization limit affects maximal growth and acetate secretion as glucose supply increases. We specified the constraint and all glucose-supply levels before running any new optimization. Varma and Palsson measured oxygen utilization in *E. coli* K-12 W3110 (ATCC 27325) grown in defined M9 medium with 2 g/L glucose at $38^\circ C$ [6]. Dissolved oxygen was maintained above 50% saturation. Their oxygen-uptake capacity of 15 $mmol\,gDW^{-1}h^{-1}$ was the slope of oxygen consumption against dry biomass in three aerobic batch experiments ($r^2=0.975$; their Figure 1). The reported aerobic glucose capacity was 10.5 in the same units (their Figure 2), inferred from growth and biomass yield. We used the reported value rather than dividing the rounded growth and yield summaries. No numerical SD or confidence interval for either capacity was assigned. This is cellular respiratory capacity measured in oxygen-replete culture, not an imposed dissolved-oxygen concentration.

The source was the unchanged 95-reaction, 72-metabolite *E. coli* core reconstruction. The eight glucose-supply limits were fixed in advance: 0, 1, 2, 4, 6, 8, 10 and 10.5 $mmol\,gDW^{-1}h^{-1}$. For each, the glucose-exchange bounds were $[-g,0]$, explicitly excluding glucose secretion. One condition retained the original oxygen-exchange bounds $[-1000,1000]$; the other changed its lower bound to $-15$. Every other source bound and all stoichiometric coefficients were retained. These edits were recorded in the biological model before calling the FBA formulation function and constructing the solver model. All eight levels and both conditions were kept, including both infeasible zero-glucose cases. The glucose levels are a designed comparison of uptake limits, not measured extracellular concentrations or measured sampling times.

We maximized the unchanged biomass objective at all 16 points and calculated two explicitly different FVA comparisons. First, we calculated acetate secretion and oxygen import with a minimum growth rate for each condition set to its maximal growth minus $10^{-7}\ h^{-1}$, with a minimum of zero. These minimum growth rates differ when the maxima differ; Supplementary Figure S17 shows acetate secretion. Separately, where both conditions were feasible at a given glucose limit, we used a shared floor of 90% of the smaller maximum and minimized and maximized acetate secretion, oxygen import and net transhydrogenase NADPH flux ($v_{THD2}-v_{NADTRHD}$). No paired common-floor comparison was assigned to an infeasible point. Changes to the linear objective used the supported explicit update of $N$ from $P$; each policy’s growth constraint was present before constructing its $N$. Each minimum or maximum is calculated separately; the extreme values of different outputs need not occur in the same flux distribution. These ranges are not statistical uncertainty intervals. Lines between sampled levels and acetate-range midpoints in Supplementary Figure S17 are visual guides; they do not locate an exact transition threshold.

There were 156 Gurobi optimizations: 16 growth solves and 140 FVA endpoints across 14 feasible points. Each growth problem was independently translated to a local HiGHS LP through SciPy, giving 16 additional solves. Both solvers classified the two zero-glucose cases as infeasible. The 168 feasible complete flux vectors were independently rechecked against all 95 source reaction bounds, 72 source balances, declared growth constraints and current objectives at absolute tolerance $10^{-7}$. Every Gurobi problem’s named coefficients, bounds and objective were compared with its stored formulation before solving. Effective Gurobi settings were read back for every solve: one thread, primal simplex, presolve off, seed zero, and feasibility/optimality tolerances $10^{-8}$. HiGHS’s one-thread option was forwarded but not read back; it is a local reference, not a production STRATA solver interface. The largest saved mass-balance residual was $1.02 \times 10^{-12}$; growth-reference differences were below $4.6 \times 10^{-15}$.

At the highest supply, the acetate range near each condition’s own maximal growth was 0–$4.36 \times 10^{-6}$ without the respiratory cap and 7.6784–7.8752 with it. At the identical shared growth floor of 0.6640039278 $h^{-1}$, however, both acetate ranges were 0–10.6228296223. Obligatory acetate secretion in Supplementary Figure S17 is therefore conditional on growth maximization, rather than a statement that acetate is obligatory at all admissible growth rates. All endpoints, including the unchanged low-supply cases and common-floor ranges, are saved in the complete report.

The model was not calibrated to the historical strain. Its non-growth ATP maintenance lower bound remains 8.39, compared with the source paper’s 7.6, and its biomass ATP coefficient remains 59.81 with the core model’s own biomass definition. The original paper used a different biomass and growth-associated maintenance parameterization. We do not interpret the calculated growth values as a recreation or validation of that experiment. The prior PPP interval was kept as a separate example rather than combined with these W3110/$38^{\circ}C$ capacities as if jointly measured. Ordinary reaction bounds and both FVA policies are available through other metabolic frameworks and direct solver functions as well.

The prespecified protocol and published-input record are recorded here:

results/strata/pi_revision_v10/respiratory_protocol.json

results/strata/pi_revision_v10/respiratory_sources.json

The complete report and independent checks on saved flux distributions are recorded here:

results/strata/pi_revision_v10/respiratory/respiratory_report.json

results/strata/pi_revision_v10/respiratory_independent_review.json

#### S1.12 Comparison of retained and combined models in both frameworks

This experiment tests retaining a separate solver model per reconstruction and using one combined model in both STRATA and COBRApy. The earlier experiment varying the number of optimizations did not include STRATA’s combined-model strategy. The new experiment used the same 100 checked AGORA2 reconstructions, three definitions of medium bounds and 30 selected objectives. The first 1, 3, 10 or 30 objectives were requested in separate new analysis processes. Every model, unavailable objective, non-positive-growth outcome, feasible zero and answer reused for identical inputs remained in the records. The combined mathematical problem contains reactions from all reconstructions and selects one reconstruction at a time using bounds. It does not describe ecological interactions. Reaction variables are shared only when literal identifiers and complete stoichiometry match. All reactions absent from the selected reconstruction are fixed to zero and its original objective and active bounds are applied.

The four strategies were STRATA retained models, STRATA one combined model, COBRApy retained models and COBRApy one combined model. Four requested counts and three new repetitions of the full comparison gave 48 complete analysis runs. Sixteen preliminary runs with four reconstructions covered the same strategy/count combinations; the full experiment began only after their saved flux distributions and reported outcomes passed the required checks. Model and requested-count orders were fixed in advance using a recorded random-number seed. The order of the three conditions rotated cyclically. Within each repetition, strategy order rotated across requested-count positions, balancing each of the four strategy positions across the four counts; order at any single count was only partially balanced over three repetitions. Technical repetitions on one host do not establish cross-machine performance or biological replication.

The earlier analysis code was retained unchanged and called by a new launching script using the new protocol, output location and four-strategy list. New comparison code checked all four strategies, including STRATA combined, rather than retaining the earlier code’s restricted comparison list. Every analysis ran in a separate process, one at a time. The launching script limited numerical libraries to one thread and used the unchanged cohort Gurobi settings: one thread, dual simplex, automatic presolve, seed zero, LP warm-start mode 2, feasibility and optimality tolerances $10^{-7}$, and a 30-second optimization limit. Required effective settings were read back. The input and implemented-code checksums were fixed before execution and checked before each analysis. The protocol stops if unchanged-input checks, numerical settings, solution checks or agreement across strategies fail; failed outcomes are not silently replaced.

Every strategy’s first-use time was measured continuously from starting its analysis process to that process’s exit. It includes loading Python packages, checking unchanged sources, reading the original inputs, preparing model and medium data, framework loading and construction, model selection and objective/bound changes, Gurobi optimization, retrieval of all fluxes and checks against the original model, compression of complete results, cleanup and final run-information writing. No separately timed preparation is added to this new primary timer. The operation breakdown retains the analysis code’s recorded timing intervals: reading inputs and defining media; combined framework loading, formulation and construction; checks, changes and answer handling; optimization; reading fluxes and checking them against the original model; saving complete flux distributions; and remaining overhead. These are not seven independently measured elementary operations. In particular, the analysis process does not save an individual duration for the initial combined-model input check, so that cost remains in the measured remainder. Components sum to the enclosing total of each actual trial. Figure S19 selects the median-total trial separately for each strategy and timing interval, rather than stacking separately calculated component medians. Later-condition components concern only the second and third media, already included in first use.

Peak process memory is measured through solver cleanup and closing the results file, before final run information is written (Linux VmHWM, the largest recorded physical-memory use). Memory of the launching script is excluded. Peaks are not additive. Medians and min–max ranges describe three observed analysis runs. Paired ratios use one strategy per framework and requested count, selected by its median over three repetitions and fixed across those repetitions; all four strategies remain visible.

Every executed LP saves all fluxes in the original reconstruction’s reaction order, losslessly compressed; reused answers reference that vector. Separate comparison code checks each distribution’s mass balances, active bounds, objective and growth requirement, and compares reported outcome, its reason and objective values across all four strategies, the common objectives in different requested counts, and repetitions. These establish FBA consistency; independent thermodynamic pipelines are not compared. Historical controls remain separate. Every new strategy may reuse information from previous optimizations and answers to identical inputs.

The prespecified protocol is in results/strata/pi_revision_v10/cohort/config/pilot_policy.json; complete checked results are in results/strata/pi_revision_v10/cohort/confirm/summary.json.

### S2 Supplementary Results

#### S2.1 Formulation dimensions

This comparison shows why the number of optimization variables and constraints depends on the formulation as well as network size. The same biological model yields solver models of very different size depending on the flux representation (Figure S1, Table S1). Splitting each flux into forward and reverse variables doubles the flux variables of a signed LP; binary direction variables and TFA constraints increase the size further. These dimensions are those of STRATA’s own builder paths and differ from the exported pyTFA problems of the construction benchmark (Table S2). Dimensions alone do not determine solver time: before solving, a solver may simplify or reformulate constraints, including those activated by binary variables (indicator constraints).

The stored records distinguish a formulation change from a biological-model change. For alternative ways to impose thermodynamic directionality (big-$M$ inequalities or solver indicator constraints; see Section S1.1), e_coli_core and iJO1366 kept their biological checksums while their mathematical checksums changed: 895 linear constraints became 471 linear constraints plus 433 indicators, and 20,140 linear constraints became 10,641 linear constraints plus 11,053 indicators. Optimal assignments transferred between the two encodings in both directions and passed the feasibility checks, with objective differences of $1.55 \times 10^{-13}$ and $2.73 \times 10^{-12}$. This shows agreement at the transferred optima, not equality of the feasible sets.

#### S2.2 Cohort strategy screen and mechanism

This historical comparison first examined which construction and reuse strategies merited a more detailed evaluation. All eight strategies were run at 25 and 100 models in three paired technical blocks (Figure S2, Table S4), and all passed the status, objective and checks of complete flux distributions. Across 48 trials and 27,000 requested answers, 18,768 solves were executed and 144 answers reused; 7,992 queries were unavailable (missing exchange reactions) and 96 product queries were skipped after numerical-zero growth. The largest independent constraint violation was $2.93 \times 10^{-10}$ and the largest spread between the 25- and 100-model answers for shared models $2.02 \times 10^{-9}$. At 100 models, 97 models grew under each anoxic diet and 99 under the oxic condition.

Keeping a separate STRATA solver model for each reconstruction was the fastest framework strategy: 27.020 s for the 100-model analysis run against 42.489 s for the fastest COBRApy strategy, the combined COBRApy model (historical label “union”; ratio 1.573; paired block ratios 1.564–1.582; 1.469 at 25 models). STRATA’s own combined model took 38.669 s, 1.10 times faster than COBRApy’s combined model. Rebuilding for every model and condition was the slowest strategy in both frameworks (50.862 and 222.501 s), so the 4.38-fold difference between the two rebuild strategies overstates the practical gain. Prepared solver files per model took 27.810 s including preparation and 19.596 s when already prepared; prepared solver files for the combined model took 43.195 and 30.234 s. Later conditions on retained models in a running process took 7.167 s (STRATA) and 7.237 s (COBRApy), and the combined-model strategies took more than twice as long (16.2 to 17.7 s) because every optimization solves the 6,308-reaction combined problem. The 100-model combined problem had 6,308 net-flux variables against 117,975 summed per-model variables (4,120 against 28,826 at 25 models).

**Table S4. All eight strategies of the cohort screen. Medians of three paired repetitions of the comparison, in seconds (internal analysis timer). “Cache” denotes retained individual solver models; “union” denotes one combined model used for one reconstruction at a time. For saved solver files, first use is the sum of separately timed preparation and query analysis runs; the Prepared column excludes preparation. Later use covers the second and third conditions on retained problems. Construction is per-model construction (or reload of prepared solver files) summed over the analysis run.**

| | 25 models | 100 models | | | |
|---|---|---|---|---|---|
| Strategy | First use | First use | Prepared | Later use | Construction |
| STRATA cache | 6.720 | 27.020 | — | 7.167 | 9.689 |
| STRATA union | 8.261 | 38.669 | — | 16.731 | 0.248 |
| STRATA rebuild | 12.140 | 50.862 | — | 30.484 | 30.488 |
| COBRApy union | 9.873 | 42.489 | — | 17.723 | 2.361 |
| COBRApy cache | 21.566 | 87.395 | — | 7.237 | 69.851 |
| COBRApy rebuild | 54.389 | 222.501 | — | 144.829 | 201.930 |
| Prepared solver files, per model | 6.871 | 27.810 | 19.596 | 6.950 | 2.823 |
| Prepared solver files, union | 9.377 | 43.195 | 30.234 | 16.179 | 0.066 |

#### Where the time differences arose in the historical 100-model confirmation.

Table S5 decomposes the internal analysis run time of the four strategies in Supplementary Figure S15. Retaining STRATA models does not outperform the combined COBRApy model by constructing faster in that comparison: the combined strategy constructs one problem in 2.345 s, against 9.798 s for 100 STRATA models. It wins because STRATA construction is inexpensive enough to retain a separate solver model per reconstruction (9.798 s against 70.767 s for COBRApy’s retained models, 7.22-fold), whereas the combined model requires more preparation and more time per optimization. Relative to retained STRATA models, the combined COBRApy model spent 8.3 s more on setup excluding its construction (mainly matching reaction variables and recording which belong to each of 100 models, 8.1 s), 4.9 s more on condition switching and 5.8 s more on solving the large combined problem, and 7.5 s less on construction. These differences between separately calculated component medians need not sum to the difference between median complete times. Median Gurobi solve times of the two retained-model strategies were close (6.717 and 6.769 s). Prepared Gurobi files tied retained STRATA models in first-use time (32.253 versus 31.556 s; paired ratios 0.990–1.035, with changing order). Retained STRATA models used more memory than the combined COBRApy model (1,928 versus 1,182 MiB peak resident memory).

**Table S5. Components of the 100-model cohort analysis run in the 100-model comparison (medians of five paired technical blocks, seconds). Setup covers reading inputs, medium bounds and, for the combined model, matching reaction variables. For the combined model, setup excludes constructing and checking that problem, which are listed under construction and input check. For prepared Gurobi files, construction lists the reload only (2.806 s), whereas Figure S15A counts preparation and reload together in the observed trial with median complete first-use time; it does not add separate component medians. Medians of components need not sum to the median analysis run time. First use is the elapsed time from analysis run launch to exit (Section S1.3); for prepared solver files it includes the preceding preparation process. Memory is median peak resident memory per analysis process.**

| | STRATA cache | COBRApy union | COBRApy cache | Prepared Gurobi files |
|---|---|---|---|---|
| Setup | 4.920 | 13.235 | 5.133 | 4.591 |
| Construction or reload | 9.798 | 2.345 | 70.767 | 2.806 |
| Gurobi input check | 2.020 | 0.104 | 1.982 | 2.060 |
| Condition switching | 1.333 | 6.189 | 1.317 | 1.122 |
| Gurobi solve | 6.717 | 12.474 | 6.769 | 6.772 |
| Retrieval and checks | 0.861 | 1.077 | 0.875 | 0.802 |
| Internal job time | 27.016 | 42.257 | 88.212 | 19.362 |
| First use (wall time) | 31.556 | 45.920 | 95.970 | 32.253 |
| Query only, files prepared | — | — | — | 21.785 |
| Later two conditions | 7.172 | 17.626 | 7.181 | 6.947 |
| Peak resident memory (MiB) | 1,928 | 1,182 | 2,340 | 1,102 |

The 20 trials of the 100-model comparison passed all checks: of 18,000 requested answers, 12,260 solves were executed, 80 answers reused, 5,580 queries unavailable and 80 product queries skipped after numerical-zero growth; the largest objective spread was $9.99 \times 10^{-10}$ and the largest independent violation $2.30 \times 10^{-10}$.

Two earlier, separate experiments on the original 25 models bound the workload. In a three-condition study with five paired blocks, retained STRATA models took 6.805 s against 10.017 s for the fastest combined COBRApy model, and changes to retained models took 1.917 and 1.926 s. In a sensitivity analysis, closing reversible single-metabolite auxiliary uptakes (excluding diet exchanges) reduced the number of growing models from 25 to 11 under both diets; the performance comparisons keep the deposited bounds, and this closure is a diagnostic alternative, not a recommended curation.

#### S2.3 Solver configuration access

This comparison asks how users declare numerical settings and check that they reached the solver. Ten Gurobi settings were applied through each interface and read back from the solver model on iJO1366 (Table S6). All 30 framework–setting pairs were applied and matched. STRATA exposes all ten through its configuration object, including explicit Gurobi-specific entries.

COBRApy and pyTFA expose five through optlang’s configuration and the other five through the underlying Gurobi model, so no tested setting was unavailable. The difference is where the policy is declared and recorded, not whether users can access the parameters. Table entries labelled “Native handle” mean accessing the Gurobi model held by the framework.

**Table S6. Access route for ten Gurobi settings. Configuration: set through the framework’s configuration object; Native handle: set on the underlying gurobipy model. Every setting was read back from the solver model.**

| Setting | COBRApy | pyTFA | STRATA |
|---|---|---|---|
| Presolve | Configuration | Configuration | Configuration |
| Seed | Native handle | Native handle | Configuration |
| Threads | Native handle | Native handle | Configuration |
| Relative MILP gap | Native handle | Native handle | Configuration |
| Integrality tolerance | Configuration | Configuration | Configuration |
| Feasibility tolerance | Configuration | Configuration | Configuration |
| Optimality tolerance | Configuration | Configuration | Configuration |
| Numerical focus | Native handle | Native handle | Configuration |
| Integrality focus | Native handle | Native handle | Configuration |
| Time limit | Configuration | Configuration | Configuration |

#### S2.4 First checked answer

This study asks how the construction results translate into time from starting Python to obtaining a checked solution. Through each framework’s own sequence of operations, STRATA reduced the median time from process start to a checked FBA optimum from 2.27 to 1.03 s on iJO1366, from 2.57 to 1.15 s on Yeast8.3.4 and from 5.88 to 1.88 s on Recon3D (split encoding; Figure S3, Table S7), a 2.21–3.12-fold difference. These are smaller than the construction ratios because start-up and solving enter the total; Gurobi solve times were close between pipelines. STRATA’s signed encoding reduced its medians further to 0.968, 1.060 and 1.661 s, but this also changes the formulation.

Independently prepared TFA problems were not equivalent: on Yeast8.3.4, pyTFA returned zero growth with 3,171 Gibbs constraints and STRATA about 0.0991 with 3,182; on Recon3D both returned about 1.68886, with 5,410 and 3,795 Gibbs constraints. The TFA panel therefore shows where each pipeline spends time but is not a matched-problem speed comparison; the construction benchmark fixes the problem instead.

**Table S7. LP workflow times (seconds). First answer: new-process medians ($n=5$), STRATA split encoding. FVA: load-to-interval medians with preprocessing disabled ($n=3$ at one analysis process; $n=2$ at 16 separate analysis processes, from the separate parallel study), STRATA signed encoding, every reaction in both directions.**

| | First answer | | FVA, 1 worker | | FVA, 16 workers | |
|---|---|---|---|---|---|---|
| Model | COBRApy | STRATA | COBRApy | STRATA | COBRApy | STRATA |
| iJO1366 | 2.266 | 1.025 | 15.60 | 11.63 | 2.47 | 2.35 |
| Yeast8.3.4 | 2.567 | 1.146 | 35.26 | 27.10 | 4.49 | 3.91 |
| Recon3D | 5.880 | 1.884 | 345.65 | 260.06 | 33.45 | 26.31 |

#### S2.5 Next checked answer

This study asks whether an existing solver model can be changed and solved again more quickly than a new model can be constructed. Keeping the existing model was the cheaper route for bound changes in both frameworks (Figure S4, Table S8): 29–44 ms in COBRApy and 32–43 ms in STRATA, with no consistent difference between frameworks. Rebuilding cost 1.27–1.43 s in COBRApy and 0.116–0.226 s in STRATA. Objective replacement was faster through STRATA’s persistent path on all three models. One exception was observed: for the Recon3D objective change, STRATA’s rebuild (0.589 s) was faster than its persistent path (0.805 s), because re-optimization after the edit took 0.801 s against 0.312 s after rebuilding. All 100 next-answer measurements returned an optimal solution; the largest objective difference between persistent and rebuild paths was $1.16 \times 10^{-7}$.

**Table S8. Next-answer operation times from loaded, solved models (seconds; medians of five repetitions), including re-optimization and common checks. Recon3D has no bound intervention under the pre-specified selection rule.**

| | | COBRApy | | STRATA split | |
|---|---|---|---|---|---|
| Model | Change | Persistent | Rebuild | Persistent | Rebuild |
| iJO1366 | Uptake bound | 0.029 | 1.273 | 0.032 | 0.116 |
| Yeast8.3.4 | Uptake bound | 0.044 | 1.434 | 0.043 | 0.226 |
| iJO1366 | Objective | 0.082 | 1.321 | 0.050 | 0.100 |
| Yeast8.3.4 | Objective | 0.072 | 1.408 | 0.047 | 0.198 |
| Recon3D | Objective | 0.880 | 4.689 | 0.805 | 0.589 |

#### S2.6 Variability analysis with one analysis process

This comparison tests complete FVA rather than construction alone. With preprocessing disabled, both frameworks issued 5,166, 7,938 and 21,204 endpoint solves and STRATA was 1.30–1.34 times faster at one analysis process (Figure S5, Table S7). This includes STRATA’s signed encoding and its analysis code; it does not isolate construction or solver speed. In the 100-reaction directionality-only MILP panels the ranking depended on the solver policy: for yeast, pyTFA and STRATA took 96.20 and 34.96 s under the loose policy but 104.56 and 138.09 s under the strict policy. Several settings change together between policies, so no single parameter is identified. Reading exported problems from file through optlang or direct gurobipy (file read) and solving endpoints separated reading from endpoint solving; these panels sample variables and are not whole-model FVA.

#### S2.7 Parallel variability and preprocessing

These tests ask how much FVA benefits from distributing its optimizations among separate processes, and whether preprocessing remains worthwhile. Both frameworks gained from parallel analysis processes (Figure S6, Table S9). With preprocessing disabled, STRATA’s total time at 16 separate analysis processes was 2.35 versus 2.47 s on iJO1366, 3.91 versus 4.49 s on yeast and 26.31 versus 33.45 s on Recon3D. On iJO1366 and yeast the STRATA advantage at 16 separate analysis processes comes from construction (0.17 versus 1.29 s on iJO1366): COBRApy’s analysis phase was faster on iJO1366 (1.185 versus 2.182 s) and yeast (2.975 versus 3.724 s), and slower on Recon3D (28.719 versus 25.887 s).

Preprocessing is enabled by default in STRATA. It reduced endpoint solves from 5,166 to 2,338 (iJO1366), 7,938 to 4,118 (yeast) and 21,204 to 12,914 (Recon3D), but its null-space calculation runs in one process and became the dominant cost. At one analysis process it was faster only for iJO1366 (10.73 versus 11.72 s without preprocessing) and slower for yeast (31.93 versus 26.98 s) and Recon3D (430.90 versus 261.13 s). At 16 separate analysis processes with the default, STRATA took 6.43 s against COBRApy’s 2.47 s on iJO1366, 19.57 against 4.49 s on yeast and 271.19 against 33.45 s on Recon3D. For parallel FVA on these models, preprocessing should therefore be disabled.

For full TFA, STRATA’s own speedup at 16 separate analysis processes relative to one analysis process was 4.35 (iJO1366), 3.63 (yeast) and 7.52 (Recon3D) under the strict policy. The pyTFA driver is sequential and prepares a different problem, so this is not a cross-framework comparison.

**Table S9. Parallel LP FVA: median total time (build plus analysis, seconds; $n=2$) at one and 16 separate analysis processes, with STRATA preprocessing disabled (off) or at its default (on). Endpoint solves are per run.**

| | 1 worker | | | 16 workers | | | |
|---|---|---|---|---|---|---|---|
| | | STRATA | | | STRATA | | Solves |
| Model | COBRApy | off | on | COBRApy | off | on | off / on |
| iJO1366 | 15.69 | 11.72 | 10.73 | 2.47 | 2.35 | 6.43 | 5,166 / 2,338 |
| Yeast8.3.4 | 35.16 | 26.98 | 31.93 | 4.49 | 3.91 | 19.57 | 7,938 / 4,118 |
| Recon3D | 345.63 | 261.13 | 430.90 | 33.45 | 26.31 | 271.19 | 21,204 / 12,914 |

#### S2.8 Sequential solving

This comparison examines the benefit of reusing a model when successive optimizations depend on previous solutions. In dynamic FBA each solution sets the next step’s uptake limit, so the problem can be kept and edited. Within STRATA, keeping the problem reduced the median of construction plus step windows from 34.32 to 1.04 s on iJO1366 and from 99.25 to 1.33 s on yeast compared with rebuilding at every step (Figure S7). The ratio was 20.39 and 13.60 for directionality-only MILPs, and 87.81 and 1.32 for full TFA, where repeated optimization dominates. LP biomass and substrate trajectories of COBRApy and persistent STRATA agreed to better than $10^{-13}$. These are within-STRATA comparisons, not STRATA-to-COBRApy speedups.

#### S2.9 Yeast thermodynamic interventions

These experiments investigate selected thermodynamic preparation choices that might explain the differing yeast growth predictions. The separate recomputation of STRATA pKa-dependent energies is reported in Section S2.11 and Figure S10; it does not explain the between-pipeline growth discrepancy.

In the pyTFA problem, source-matched marginal widths alone already prevented growth, and the shared-uncertainty variant gave the same result. Applying the released yETFL membrane-name rule removed 1,292 of 3,171 Gibbs constraints, leaving 1,879 (with 7,224 nonzero coefficients on the 270 uncertainty components); both variants remained at numerical-zero growth with solver-reported upper bounds of zero. A separate sensitivity analysis with a uniform ionic strength of 0.25 M in all compartments reproduced all 3,171 source means first (to $3.7 \times 10^{-15}$ kJ/mol), changed 1,267 means, and also left both variants at zero growth. These are negative results: the yeast discrepancy between the pipelines remains unexplained, and each intervention is recorded constraint by constraint.

#### S2.10 Constraint extensions

These tests ask whether familiar additional modeling constraints can be recorded with the base formulation and retained after reconstruction of the solver model. An added constraint is stored as a named constraint in the mathematical problem, which can be listed, saved and used to rebuild the solver model. We added three extensions to a directionality-constrained iJO1366 MILP (Figure S9): a flux-coupling inequality, an integer cut that excludes one previously obtained combination of binary values, and a biomass cap that can be exceeded by a bounded additional variable, with an objective penalty for that excess (a soft cap and slack variable). The coupling constraint reduced the optimum from 0.98664 to 0.34842 and the soft cap to 0.49332, identically in STRATA and pyTFA. The exclusion cut changed the selected binary assignment while leaving the optimum at 0.98664: excluding one assignment need not remove every optimal flux state. All three added constraints were still present after the augmented STRATA mathematical problem was used to rebuild the solver model, and after pyTFA’s convert(). pyTFA could express all three extensions; STRATA’s contribution is that they are stored in the same mathematical problem as the base constraints.

#### S2.11 STRATA pKa preprocessing audit

This audit asks whether an internal preparation change can be traced through the energy constraints even when the growth optimum does not change.

Independently prepared pyTFA and STRATA problems from Yeast8.3.4 differed in Gibbs-energy coverage and uncertainty handling (3,171 versus 3,182 Gibbs constraints), and returned zero growth and about 0.0991 $h^{-1}$, respectively. Comparing named mathematical constraints makes such preparation differences inspectable without treating the two problems as identical.

In the STRATA problem, an independent recomputation from the stored input values reproduced the original reaction means before making STRATA’s own legacy ionic-strength adjustment of pKa values consistent with its declared zero-ionic-strength input convention [7]. This internal audit concerned STRATA’s implementation consistency. With uncertainty widths and other preparation fields held fixed, the update changed the standard transformed energies of 606 metabolites and 1,226 of 3,182 reaction means, by up to 21.486 kJ/mol (Figure S10A,B). The named constraints made it possible to regenerate and compare each dependent total-Gibbs interval and directionality-deactivation constraint: this required five constraint additions and five removals. Leaving those derived quantities unchanged would have clipped the corrected values.

The solver-reported biomass maximum remained about 0.0990931420 $h^{-1}$ before and after the STRATA preprocessing update (Figure S10C). Checks on all returned variable values and a separate LP with the reaction directions fixed established feasibility at biomass 0.05 $h^{-1}$ in both versions; this feasible solution does not independently certify the reported maximum. The six pre-specified diagnostic reactions include two negative controls whose means remained unchanged. The unchanged solver-reported growth optimum did not reveal the changes in standard transformed energies; those changes were visible in the dependent-constraint record.

This is a traceability example, not a validation of the source pKa values or an explanation of the between-pipeline growth discrepancy. The database’s pKa reference conditions remain undocumented. Shared-uncertainty, changes to thermodynamic coverage and ionic-strength interventions in the pyTFA problem also failed to restore growth, so the discrepancy remains unresolved (Figure S8 and Section S1.6).

#### S2.12 Full direct-solver construction controls

These controls quantify how much time recreating interface-level objects and constructing the solver model adds beyond direct solver calls when every route receives the same mathematical coefficients. The complete four-route comparison is retained in Figure S11 and Table S10. The direct routines reconstruct the same exported mathematical problems through the Gurobi Python interface. The constraints-added-individually routine uses one addLConstr call per ordinary linear constraint; matrix construction uses addMVar/addMConstr. The original artwork calls these “Gurobi per-row” and “Gurobi matrix API”, respectively. This is a comparison of generic construction routes on fixed exports, not evidence that a new handwritten implementation is required for each metabolic model. The full metabolic-data preparation and original FBA/TFA formulation are outside the timer in every route.

**Table S10. Complete fixed-problem interface-preparation and solver-model-construction medians in seconds ($n = 11$). “Direct rows” means Gurobi constraints added individually; Direct matrix means Gurobi sparse matrix construction. Every route produced identical solver inputs. The measurement boundaries are those of main-text Figure 1B and Supplementary Section S1.2.**

| Model | Problem | optlang | STRATA | Direct rows | Direct matrix |
| --- | --- | --- | --- | --- | --- |
| iJO1366 | LP | 0.252 | 0.057 | 0.029 | 0.020 |
| Yeast8.3.4 | LP | 0.441 | 0.085 | 0.042 | 0.028 |
| Recon3D | LP | 2.131 | 0.245 | 0.110 | 0.075 |
| iJO1366 | TFA MILP | 2.845 | 0.261 | 0.093 | 0.066 |
| Yeast8.3.4 | TFA MILP | 7.321 | 0.480 | 0.159 | 0.114 |
| Recon3D | TFA MILP | 34.943 | 1.259 | 0.387 | 0.283 |

Direct use of the Gurobi Python interface constructed these problems faster than either framework. STRATA took 2.0–2.2 times as long for LPs and 2.8–3.3 times as long for TFA as the control adding constraints individually, and 2.9–4.5 times as long as matrix construction (Figure S11). These controls identify remaining construction time. The same routines read all tested mathematical exports; they do not read biological reconstructions or carry out thermodynamic preparation and metabolic formulation. Part of STRATA’s TFA construction time is spent saving a record of the mathematical problem, which is used to check supported later updates; the re-run did not time this step separately. Most remaining time constructs solver constraints individually. Direct matrix construction is a possible implementation improvement, not a new capability established by the present comparison.

Construction route did not change optimization in Gurobi. Per-problem median solve-time ratios relative to constraints added individually were 0.995–1.012; individual ratios ranged from 0.516–2.120 for LPs and 0.847–1.349 for TFA. Simplex iteration and branch-and-bound node counts were identical across routes for all 96 optimization questions per problem. Retrieving all variable values was 1.72–2.06 times faster through STRATA than optlang, but this smaller, millisecond-scale gain does not drive the construction claim (Supplementary Figure S11C,D).

#### S2.13 Architecture and execution patterns

This diagram connects the stored modeling information to alternative ways of executing independent or successive optimizations.

#### S2.14 Explicit checks on solver-model reuse

These tests check whether unsupported edits are refused before changing an existing solver model. All 32 controlled unsupported-change cases were rejected before any solver access, preserving the recorded baseline (Figure S13; Section S1.7). The six update-scope checks accepted existing variable-bound changes in both solver interfaces and accepted compatible constraint-bound and linear-objective changes only in Gurobi. The four explicit parameter-readback checks accepted a matching setting and reported two deliberate mismatches and one unreadable required value. These tests show which proposed changes are refused or accepted by the specified functions. They do not compare error rates against COBRApy or pyTFA. In particular, the separate biological, mathematical and solver objects are a consistency responsibility of this design; the checks do not automatically propagate biological edits or inspect all direct solver changes.

#### S2.15 Preparation refusal

This example illustrates when missing or uninformative input data lead to an explicit refusal instead of an apparently valid prepared model. STRATA’s thermodynamic preparation records coverage as the fraction of non-exchange reactions with computed energies and can refuse an input. In an earlier panel, data were available for 74 of 75 non-exchange reactions of e_coli_core and 1,652 of 2,253 of iJO1366, both growing. The default preparation of iSO783 was refused because its stored metabolite charges are entirely zero, so charge balance carries no information; an explicit diagnostic override allowed solving with 539 of 775 reactions covered, and is reported as such. Coverage counts constraints included, not their physical correctness.

#### S2.16 Historical requested-count study including prepared solver files

This historical study asks how the number of requested objectives changes the contribution of construction to total analysis time. Its preserved results belong to the earlier four-strategy experiment, including prepared MPS files (Figure S16). They are not pooled with the new retained/combined comparison in both frameworks.

The four requested optimization counts produced 300, 900, 3,000, 9,000 answer slots per trial and 298, 613, 1,784, 5,131 newly executed solves, respectively. The corresponding unavailable counts were 0, 279, 1,191, 3,744; queries suppressed after qualified non-positive growth numbered 0, 4, 13, 91. Reusing answers for identical bounds and objectives affected 2, 6, 20, 60 requested slots. Accepted answers included 7, 19, 61, 521 near-zero optima (growth or maximum secretion rates) and 0, 0, 0, 0 objectives at their upper limit implied by reaction bounds alone. The latter counts include reused answers; no independently validated phenotype is inferred.

Among the two COBRApy strategies, the combined model was faster than retained individual models at requested counts 1, 3 and 10; at 30, retaining individual models was faster. The preferred COBRApy reuse strategy therefore changed within the measured range. Ratios of median COBRApy to median STRATA first-use time were 1.40, 1.42, 1.74, 1.70, and the observed paired ratio ranges by requested count were 1: 1.38–1.40; 3: 1.32–1.46; 10: 1.71–1.76; 30: 1.65–1.73. MPS-file preparation-inclusive times were derived sums, not contiguous enclosing timers. All 93,912 saved complete flux distributions from newly executed solves were checked against the original reconstruction’s stoichiometry, active bounds, objective and growth floor. The largest scalar objective difference was $1.36 \times 10^{-9}$; the largest discrepancy in original-model constraints, bounds, objective or growth requirement was $3.12 \times 10^{-10}$.

**Table S11. Timings by requested optimization count, in seconds (medians of three paired technical blocks on 100 models and three conditions). The requested count includes maximal growth. First use covers the complete new analysis process; for prepared solver files it is the sum of separately measured preparation and analysis processes. Prepared-only analysis assumes that the files already exist.**

| Requested | STRATA | COBRApy | COBRApy | MPS | MPS |
| --- | --- | --- | --- | --- | --- |
| objectives | retained | combined | retained | prep + analysis | prepared only |
| 1 | 27.39 | 38.44 | 93.82 | 27.63 | 17.00 |
| 3 | 35.34 | 50.33 | 97.82 | 33.55 | 22.65 |
| 10 | 50.13 | 87.13 | 118.72 | 49.13 | 38.63 |
| 30 | 94.12 | 187.20 | 160.20 | 91.13 | 80.24 |

#### S2.17 Historical five-block cohort confirmation

This separate historical confirmation examines the source of the gain for three optimizations per model-condition, using more repetitions. All 20 trials passed status, objective and full-flux checks; the largest constraint or bound violation was $2.3 \times 10^{-10}$. The conditions had 97, 97 and 99 growing models. Prespecified exchanges absent from a model were unavailable, feasible zero secretion rates were kept as zero, and no model was removed.

Retaining one STRATA solver model per reconstruction gave a median complete first-use time of 31.556 s, compared with 45.920 s for the combined COBRApy model, its fastest strategy (Figure S15A; Table S12). This is 14.364 s or 31.3% less, with within-block ratios of 1.42–1.46. Retaining 100 COBRApy solver models took 95.970 s.

The combined COBRApy model itself was quick to construct: 2.345 s versus 9.798 s in total for 100 STRATA models. The practical gain came from a sequence of effects. Constructing the same 100 individual models through COBRApy took 70.767 s, or 7.22 times longer, which made that strategy expensive. STRATA could afford individual models containing only each reconstruction’s reactions (median 1,094). Solving in Gurobi then took essentially the same time through both retained-model strategies (6.717 and 6.769 s). The combined model avoided most construction but paid for aligning all 100 reconstructions into common variables, changing bounds to select each member and solving the larger 6,308-reaction problem. Relative to STRATA’s retained models, its median component times were 8.3 s higher for setup, 4.9 s higher for condition/bound updates and 5.8 s higher for Gurobi solving; its construction saving was 7.5 s. These are differences between component medians, not an additive decomposition of the difference between median complete times. Supplementary Table S5 gives all component medians.

Figure S15A instead decomposes a single observed trial per strategy: the trial with median complete first-use time. Its actual, non-overlapping recorded operations sum to that trial’s total. This avoids creating an artificial trial by adding component medians. Figure S15B uses the corresponding median-ranked later-condition trial independently. Where the old measurements combine operations, the figure retains a combined block or a clearly labeled remainder rather than inventing substep timers.

Prepared MPS files and already-constructed solver models show the limits of the first-use advantage. File preparation plus analysis took 32.253 s, a tie with STRATA (paired ratios 0.990–1.035, changing order between blocks); reading already prepared files and analyzing them took 21.785 s. The second and third conditions inside the same analysis run took 7.172 s for STRATA and 7.181 s for COBRApy when their individual solver models were already in memory (Figure S15B); these phases are included in complete first use. The gain is therefore specific to work for which construction has not already been paid. It also costs memory: median peak process memory was 1,928 MiB for retained STRATA models, 1,182 MiB for the combined COBRApy model, 2,340 MiB for retained COBRApy models and 1,102 MiB for prepared MPS files (Figure S15C). Memory peaks are not additive operation costs and are plotted separately. The full eight-strategy screen, including rebuilding and STRATA’s combined model, remains in Supplementary Figure S2.

**Table S12. Historical cohort medians in seconds over five paired technical blocks: 100 independently analyzed models and three conditions, each asking for growth, maximal acetate and butyrate secretion rates. Complete first use runs from process launch to exit and includes construction; prepared MPS files include their preparation. Prepared-only analysis assumes that the files exist. Later use covers the second and third conditions within the same analysis run and is already included in first use.**

| Strategy | First use | Prepared only | Later use |
| --- | --- | --- | --- |
| STRATA retained models | 31.556 | – | 7.172 |
| COBRApy combined model | 45.920 | – | 17.626 |
| COBRApy retained models | 95.970 | – | 7.181 |
| Prepared MPS files | 32.253 | 21.785 | 6.947 |

#### S2.18 Published intracellular-flux interval: complementary example

This example tests whether a published intracellular-flux interval restricts feasible fluxes even when its effect on maximal growth is small (Figure S14). At the common growth floor, the selected interval narrowed the net-transhydrogenase NADPH range by 63.9%, while maximal growth changed by 0.38%. Section S1.10 describes the mapping from published fluxes to model reactions, the use of measurements from separate summaries, and the numerical checks.

#### S2.19 Respiratory capacity: illustrative physiological constraint

This illustrative example asks how a measured physiological limit changes a familiar prediction: growth and acetate secretion as glucose supply increases (Figure S17). This example illustrates specifying a biological assumption once and reusing the same analysis across nutrient conditions. Varma and Palsson measured maximal oxygen utilization of 15 and reported an aerobic glucose-utilization capacity of 10.5 $mmol gDW^{-1}h^{-1}$ in *E. coli* W3110 [6]. We transferred the oxygen-uptake limit to the core model and compared it with the original oxygen bound at eight prespecified glucose-uptake limits: 0, 1, 2, 4, 6, 8, 10 and 10.5. Bounds were recorded in the biological model before formulating $P$ and constructing $N$. The published capacity describes cellular respiration in oxygen-replete culture, not an external oxygen concentration.

The two cases had the same maximal growth at glucose limits 1–6. At 10.5, the respiratory constraint reduced maximal growth from 0.919754 to 0.737782 $h^{-1}$ (19.8%). Near each case’s own maximal growth, the acetate-secretion range changed from approximately zero to 7.678–7.875 $mmol gDW^{-1}h^{-1}$. This difference depends on comparing each case near its own best growth rate. When both are instead required to grow at least 0.664004 $h^{-1}$, they admit the same acetate range, 0–10.623. Neither zero-glucose case has a feasible flux distribution: without this carbon source, the model cannot meet its unchanged non-growth ATP maintenance requirement. All conditions and flux-range minima and maxima, including unchanged results, were retained. All 156 Gurobi optimizations passed the stated checks, and 16 growth LPs formulated and solved independently with alternative software confirmed the growth results (Supplementary Section S1.11).

The example illustrates a physiological bound and reusable analysis, rather than a capability exclusive to STRATA or validation of the original experiment. The core biomass and maintenance were not recalibrated to W3110. A complementary example adds a measured interval for the pentose phosphate pathway (PPP) flux ratio to the stored mathematical problem (Supplementary Figure S14).

#### Data and code availability

The source code, tutorials and the benchmark and figure scripts are available at https://github.com/EPFL-LCSB/stoika. Release v0.2.0 is the annotated tag v0.2.0 (commit 17dc24c5ad49024cab0df07924051cd399cd6688, 3 December 2026). It is archived on Zenodo with the reproducibility materials under the version-specific DOI 10.5281/zenodo.24800068 (https://doi.org/10.5281/zenodo.24800068; main-text reference 23). The record holds the v0.2.0 source archive; REPRODUCE.md, which gives for each figure and table its inputs, code state, command and expected outputs; the result records; the six exported optimization problems (Table S2); the cohort models and records; the historical code states (revision e3db1c10 with its recorded changes and revision 08e3c157); and a manifest with SHA-256 checksums. The code states are deposited in filtered form: REPRODUCE.md lists the withheld files and the comment-only edits, with the reasons. The reported measurements were taken with the historical code states (Section S1.2), not with v0.2.0. The software is released under the Apache License 2.0 and the authors’ records and documentation under CC BY 4.0; third-party files keep their own licences. Running the solver-based code requires the user’s own Gurobi installation and licence.

### S3 Additional workflow and benchmark details

We provide the workflow operations, reconstruction sizes, full fixed-problem timing comparison and editing-route responsibilities in Tables S13–S16. Listing S1 gives the complete sequence of medium specification, formulation and solver model construction. Figures S18 and S19 describe the cohort strategies and their measured operation times. The metabolic model, stored optimization problem and solver model retain the notation used in Section S1.1.

#### S3.1 Workflow operations and medium specification

**Table S13. Operations from a metabolic reconstruction to a checked flux solution. Function names are representative STRATA entry points; startup is a Python process operation. Thermodynamic preparation applies to TFA. Solving and result retrieval can occur within one function call; these operations do not imply seven independent timers.**

| Operation | Function or access | Explanation |
| --- | --- | --- |
| Startup | Python startup; import | Start the analysis process and import the required packages. |
| Read model | load_model_auto_detect | Read reactions, metabolites, stoichiometric coefficients, flux bounds and annotations from a reconstruction file. |
| Prepare data | setup_thermo_model; prepare_thermo_data | Associate thermodynamic data with the model and calculate quantities for its specified pH, temperature and ionic strength. |
| Formulate problem | build_fba_problem; build_tfba_problem | Generate variables, bounds, constraints and the objective in the stored optimization problem, independently of a solver model. |
| Construct solver model | build_problem_from_abstract | Instantiate the corresponding solver-specific variables, bounds, constraints and objective in the solver model. |
| Solve | optimize() | Minimize or maximize the objective subject to the imposed constraints; report the optimization outcome and solution values. |
| Retrieve/check | solution.primals; example-specific checks | Obtain reaction fluxes, verify mass balances, applicable bounds and additional constraints, and record the checked answers. |

**Listing S1. From medium specification to a growth prediction. Imports are omitted; the complete checked example is examples/strata/medium_bounds.py. Reaction bounds are set on the metabolic model before formulating the optimization problem and constructing the solver model.**

```
# Read the metabolic reconstruction
model = load_model_auto_detect("models/e_coli/e_coli_core.json")

# Define the medium using exchange-reaction bounds
model.reactions.get_by_id("EX_glc__D_e").lower_bound = -5.0
model.reactions.get_by_id("EX_ac_e").lower_bound = 2.0

# Formulate FBA, then construct and optimize the solver model
problem = ProblemBuilder().build_fba_problem(model, representation="signed_net")
solver = GurobiInterface(model_name="medium_bounds")
solver.build_problem_from_abstract(problem, config=SolverConfig(
    output_verbosity_level=0, solver_specific_params={"gurobi": {"Threads": 1}}))
solution = solver.optimize()

# Read the predicted growth and acetate secretion rates
print(solution.objective_value, solution.primals["EX_ac_e"])
```

#### S3.2 Reconstructions and fixed-problem timings

**Table S14. Metabolic reconstructions used in the construction benchmark. The last column counts the stoichiometric coefficients linking participating metabolites to reactions.**

| Model | Reactions | Metabolites | Stoichiometric coefficients |
|---|---|---|---|
| iJO1366 | 2,583 | 1,805 | 10,183 |
| Yeast8.3.4 | 3,969 | 2,670 | 14,909 |
| Recon3D | 10,602 | 5,835 | 40,776 |

**Table S15. Joint time to recreate interface-level mathematical objects and construct the solver model for the same exported problem through the tested framework routes (median seconds over 11 repetitions). Saved time is the difference of the unrounded medians; Ratio is optlang/STRATA. Loading, thermodynamic preparation, the original metabolic formulation, startup, solving and checking are excluded. Direct Gurobi controls are retained in Supplementary Figure S11.**

| Model | Problem | optlang (s) | STRATA (s) | Saved (s) | Ratio |
|---|---|---|---|---|---|
| iJO1366 | LP | 0.252 | 0.057 | 0.194 | 4.4 |
| Yeast8.3.4 | LP | 0.441 | 0.085 | 0.356 | 5.2 |
| Recon3D | LP | 2.131 | 0.245 | 1.886 | 8.7 |
| iJO1366 | TFA MILP | 2.845 | 0.261 | 2.584 | 10.9 |
| Yeast8.3.4 | TFA MILP | 7.321 | 0.480 | 6.841 | 15.3 |
| Recon3D | TFA MILP | 34.943 | 1.259 | 33.684 | 27.7 |

#### S3.3 Where edits are retained

Editing the metabolic model records biological information before formulation. An edit recorded only in the stored optimization problem is retained when that problem is saved and used to construct a new solver model. A direct solver-model edit remains in that solver model or a separately saved solver file; it does not automatically change the stored problem or metabolic model. Supported updates can transfer compatible edits in the stored problem to an existing solver model, while structural changes require constructing a new solver model.

**Table S16. Choosing an editing route. A reaction requires both a flux variable and its participating stoichiometric coefficients; adding a variable alone is insufficient. The executed PGI example concerns FBA; TFA reaction additions also require their thermodynamic formulation.**

| Entry point | Typical task and user | Work needed for a reaction | Where the change is retained and reused |
|---|---|---|---|
| Metabolic model $\theta$ | Reconstruction curation; biological model users | Add stoichiometry, bounds and annotations; formulate $P$ and construct $N$ | Biological reaction retained; reapply any assumptions recorded only in an earlier $P$. |
| Stored optimization problem $P$ | Additional flux relations or formulation development; method developers | Add flux variable and balance coefficients; construct $N$ | Mathematical change retained in saved $P$; biological annotations remain in $\theta$. |
| Solver model $N$ | Solver-specific investigations; advanced users | Add solver variable and coefficients; PGI example uses internal access specific to Gurobi | Save $N$ as a solver file for reuse; changes are absent from unchanged $P$ and $\theta$. |

##### S3.4 Use of AI-assisted tools

Denis Joly wrote the initial manuscript and established its structure from the authors’ research. ChatGPT (OpenAI), OpenAI Codex and Anthropic Claude Code were subsequently used to assist with proofreading and revision of author-written text for grammar, clarity and consistency.

Codex and Claude Code also assisted with software development under author supervision. During the final revision, AI-assisted scripts were used to correct figure labels and to redraw the author-specified schematic in Figure 4; the plotted benchmark results were preserved.

The authors directed the work, assessed the suggested changes against the intended scientific meaning and research records, and retain responsibility for the code and the scientific content and final wording of the manuscript.

### Figures

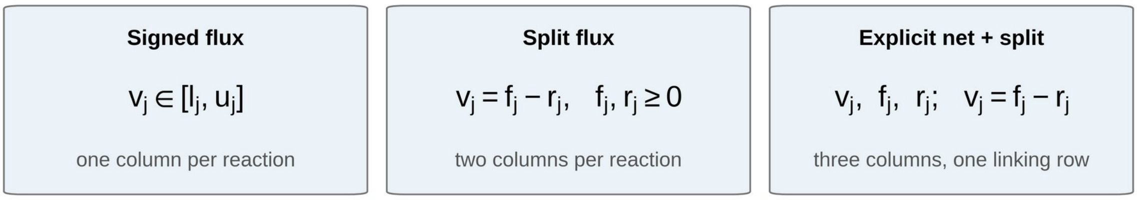


**Figure S1. Alternative mathematical representations of fluxes available in STRATA.**

A signed representation keeps one flux variable per reaction. A split representation writes $v_j = f_j - r_j$, with nonnegative forward and reverse flux variables. An explicit-net representation keeps $v_j$, $f_j$ and $r_j$, with the linking equality $v_j - f_j + r_j = 0$. Directionality-constrained formulations use separate binary variables for forward and reverse flux and prevent both directions from being active simultaneously. The explicit-net formulations counted in Table S1 also include a third binary variable for the unused state. Full TFA adds metabolite log-concentrations, reaction energies and Gibbs-energy constraints. Table S1 gives the dimensions of these implemented formulations.

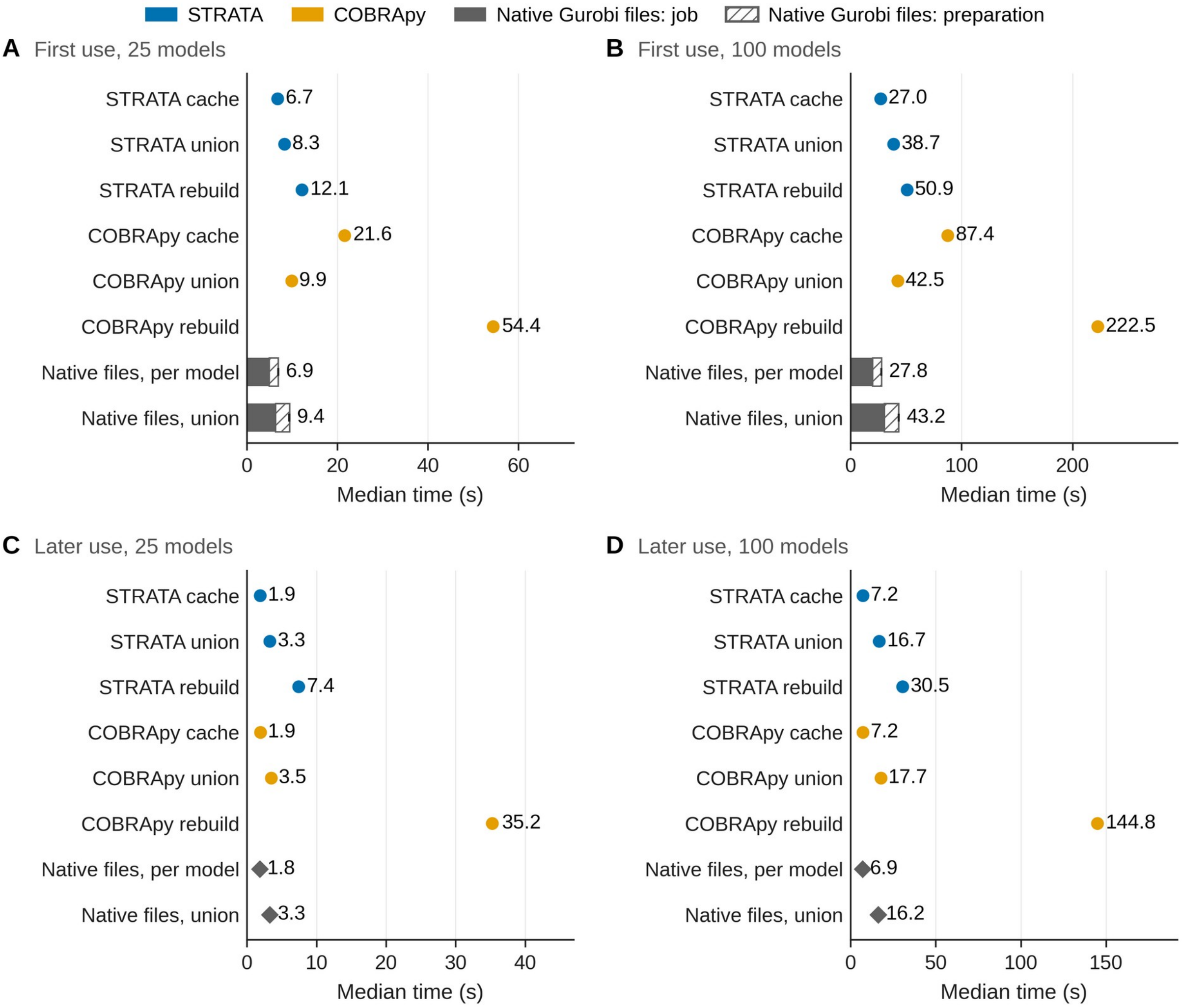


**Figure S2. Cohort strategy screen across 25 and 100 AGORA2 models.**

**A**, **B**, first use at 25 and 100 models; **C**, **D**, the two later conditions on retained models. “Cache” means retaining a separate solver model per reconstruction; “union” means selecting one reconstruction at a time from a combined model. All eight strategies returned the same checked answers. Hatching marks preparation of saved solver files. Points: medians; intervals: min–max; file-based first-use bars show analysis and preparation components. $n=3$ paired technical blocks. Internal-timer sums from a separate screen; absolute times are not comparable with the first-use times of Figure S15. Cohort size and composition change together, so the two sizes do not define a scaling law.

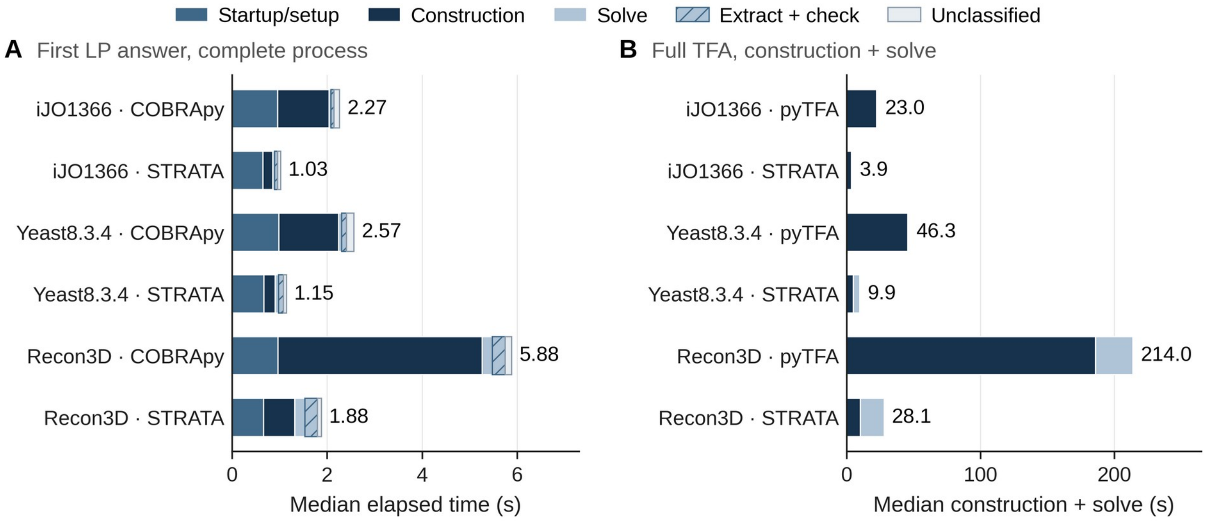


**Figure S3. First checked answer through each framework’s own pipeline.**

**A**, LP: median new-process time ($n=5$), split into start-up, construction, solving, extraction and checks, and an unclassified remainder; bar length equals the median complete process time. STRATA uses the split encoding. **B**, full TFA: median construction plus solve time ($n=5$), not full process time; each framework uses its own thermodynamic preparation, so growth and Gibbs-constraint counts differ and the bars are not a matched-problem comparison.

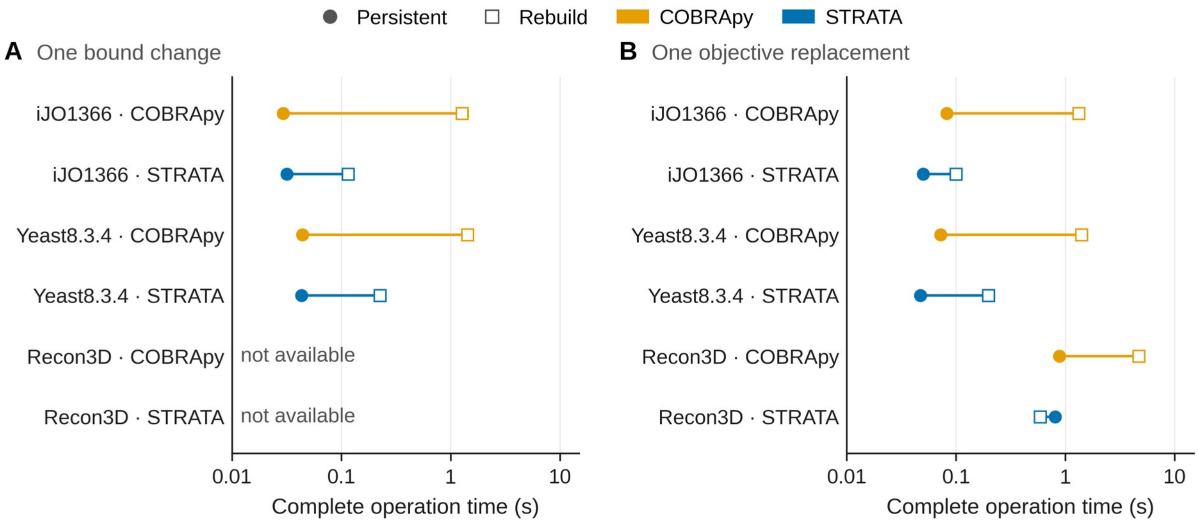


**Figure S4. Next checked LP answer, starting from loaded and solved models.**

**A**, one uptake-bound change; **B**, one objective replacement. Filled circles: persistent (change in place); open squares: rebuild. Each operation includes the change or rebuild, re-optimization and the recorded check. Points, medians; whiskers, min–max ($n = 5$); logarithmic axis. Ranges are smaller than the symbols. Persistence is faster in most cells; the Recon3D objective change is faster after a STRATA rebuild. Recon3D has no bound intervention under the pre-specified selection rule.

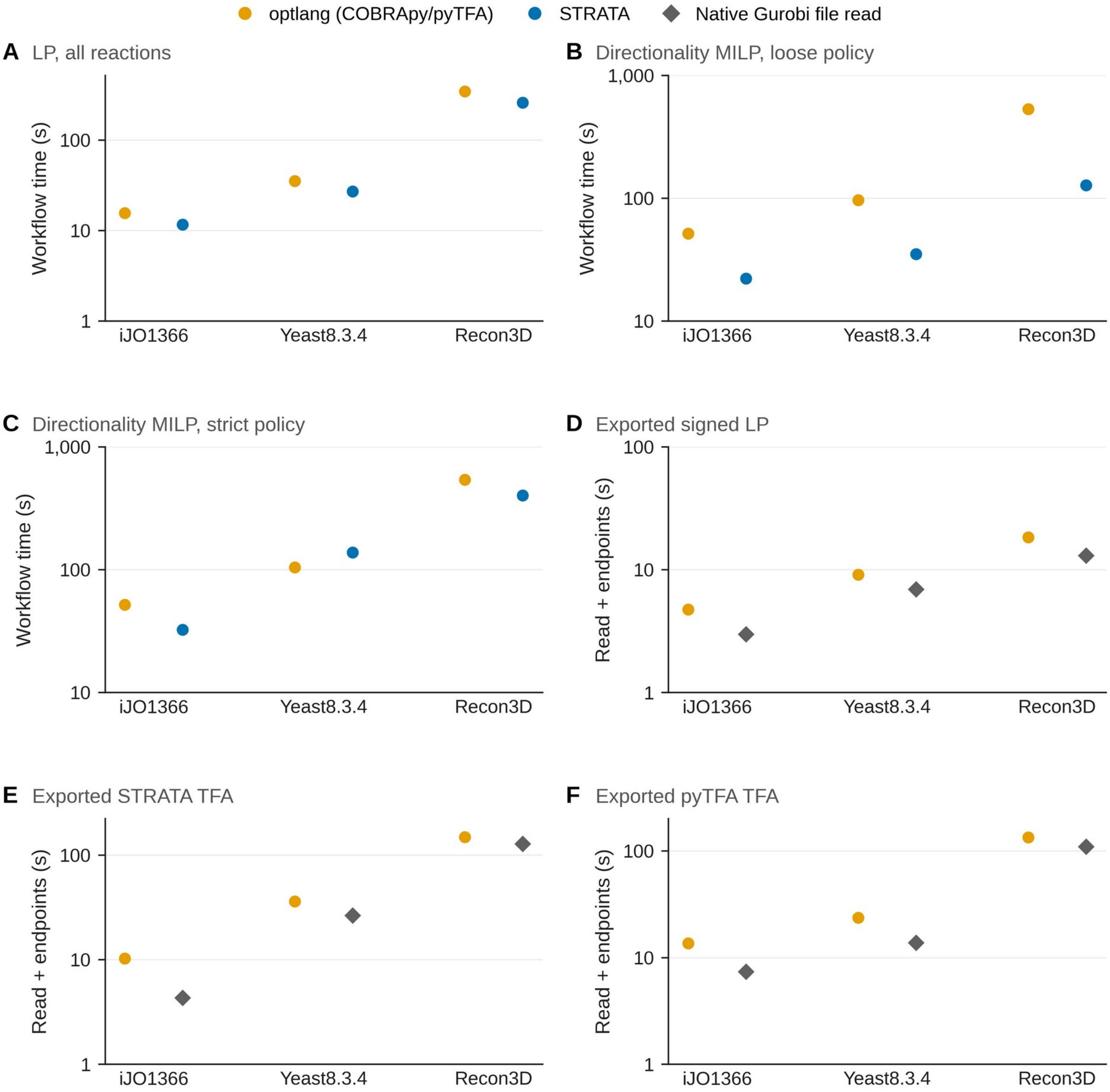


**Figure S5. Serial variability analysis.**

**A**, LP FVA, all reactions, preprocessing disabled ($n=3$). **B**, **C**, directionality-only MILP over 100 reactions under the loose and strict solver policies ($n=2$); no Gibbs-energy constraints. Workflow time runs from the loaded model to the intervals. **D**–**F**, exported signed LP, STRATA TFA and pyTFA TFA problems read from file and re-solved through optlang or direct gurobipy (file read) ($n=2$ per model; 400 variables per LP, 60 per MILP); read + endpoints is reading the file plus endpoint solving. Points: medians; intervals: min–max; logarithmic axes.

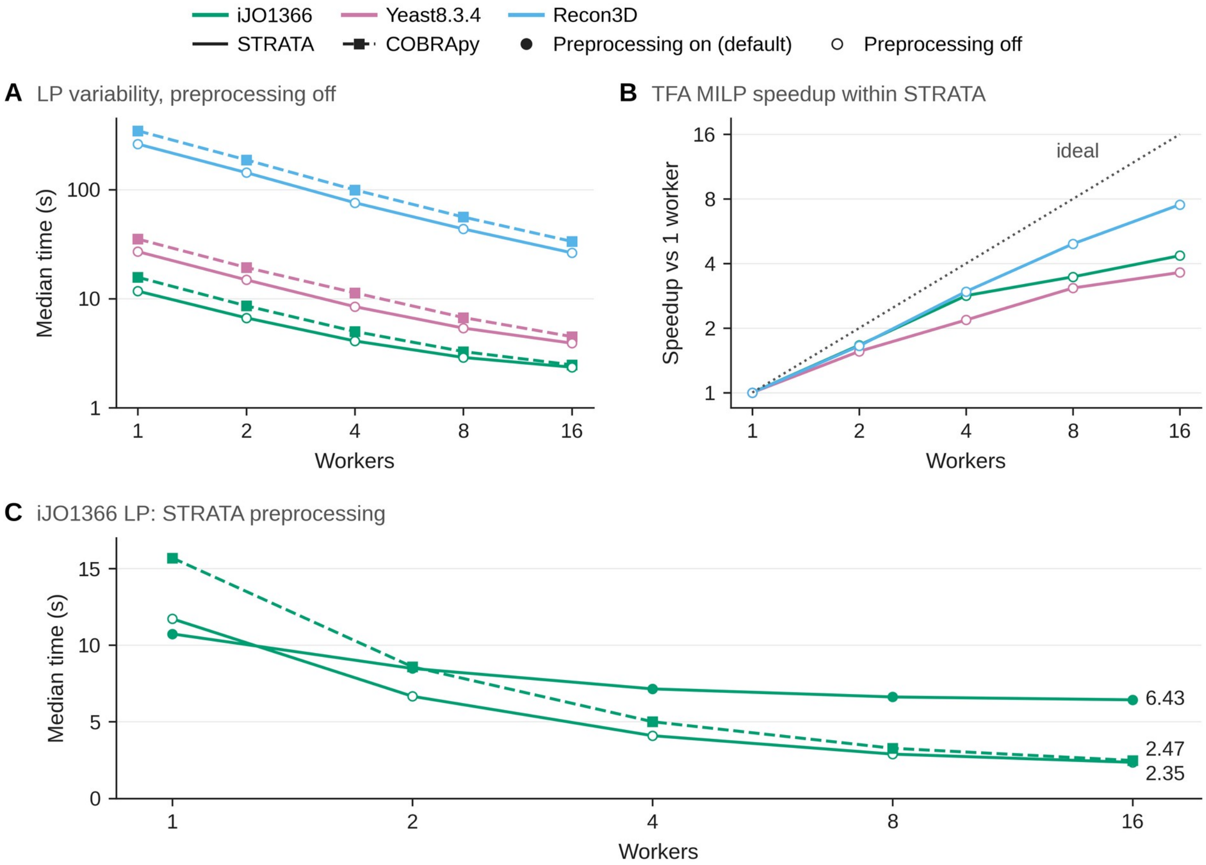


**Figure S6. Parallel variability at one, two, four, eight and 16 separate analysis processes (medians, $n = 2$).**

Workers are separate analysis processes. **A**, LP FVA with preprocessing off; colors mark models, solid lines STRATA and dashed lines COBRApy. **B**, STRATA TFA speedup over its own single-process median under the strict policy (dotted line: ideal); not a cross-framework comparison. **C**, iJO1366 STRATA with preprocessing on (default) and off, and COBRApy. Preprocessing identifies redundant FVA optimizations from the stoichiometric matrix, then omits them. This initial calculation runs in one process and dominates as more analysis processes are added. Axes in A and B are logarithmic.

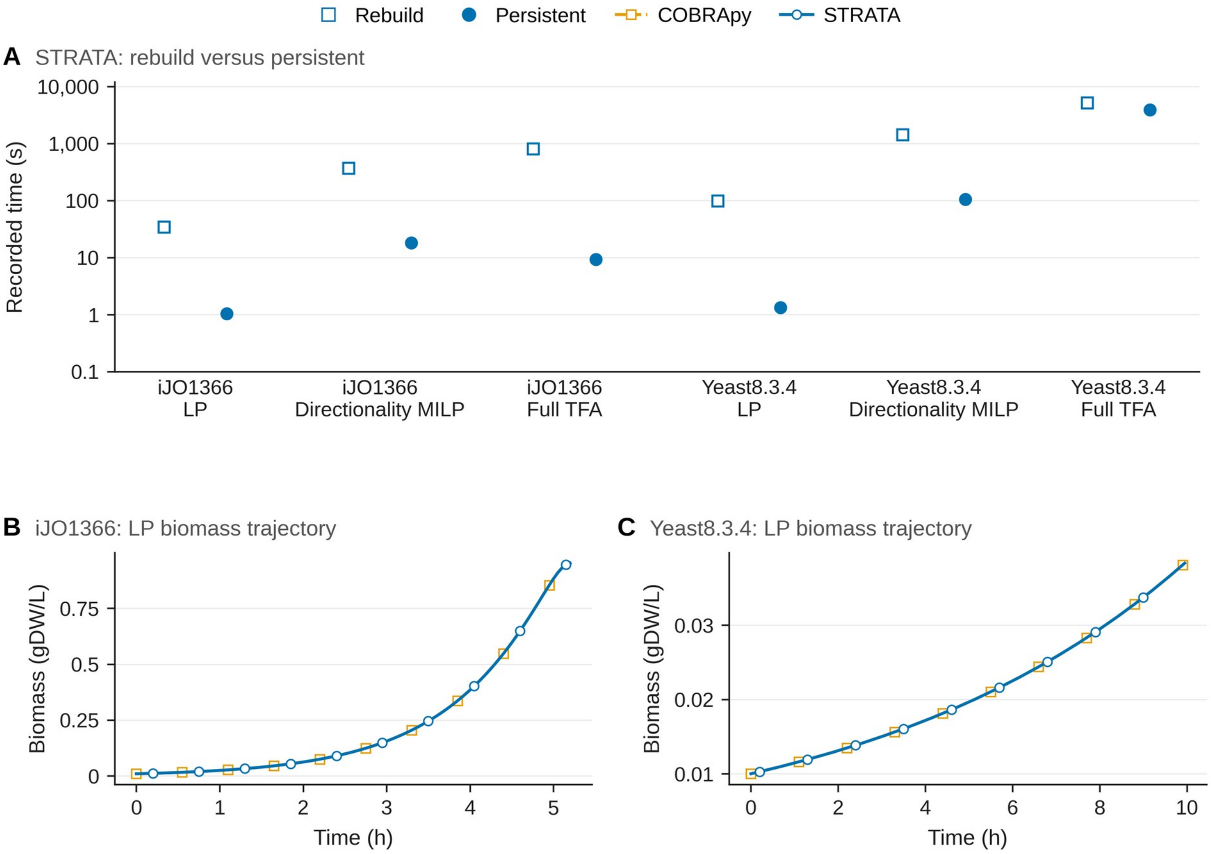


**Figure S7. Sequential (dynamic FBA) solving.**

**A**, rebuild (open squares) versus persistent (filled circles) STRATA problem for LP, directionality-only MILP and full TFA; the time sums initial construction and per-step windows (medians with min–max intervals, $n=3$; logarithmic axis). **B**, **C**, LP biomass trajectories of COBRApy and persistent STRATA on iJO1366 (B) and Yeast8.3.4 (C), which overlap. Cross-framework times are not compared because returned outputs and solver settings differ. Recon3D is absent under the scenario-selection rule.

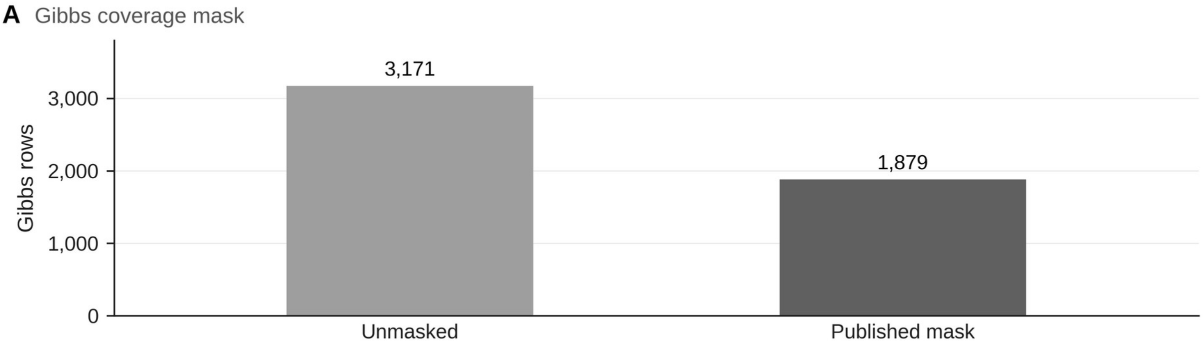


**Figure S8. A change in which pyTFA yeast reactions receive thermodynamic constraints.**

“Gibbs rows” means reaction-energy constraints; “mask” means the selected set of constrained reactions. These constraints fall from 3,171 to 1,879 after applying the released yETFL membrane-compartment name rule, which removes 1,292 constraints. Both marginal and shared-uncertainty variants give numerically zero biomass before and after changing that selection (largest $2.6 \times 10^{-10}$; solver-reported upper bounds zero). These four growth outcomes are not plotted. A separate uniform 0.25 M ionic-strength sensitivity changes 1,267 means and also leaves both uncertainty variants at zero growth. The rule does not reproduce the full yETFL expression model, and neither intervention resolves the between-pipeline growth discrepancy. The internal STRATA pKa preprocessing audit is shown separately in Figure S10.

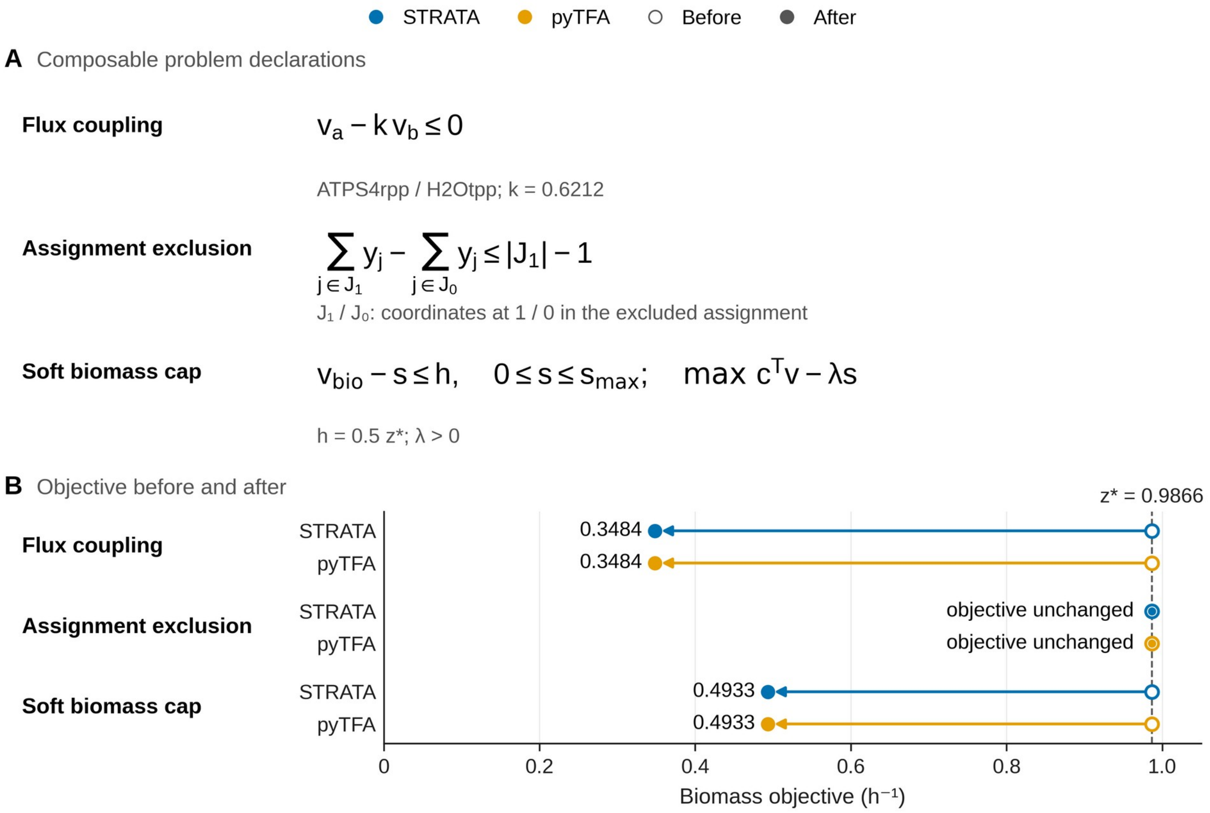


**Figure S9. Three extensions declared on a directionality-constrained iJO1366 MILP.**

“Composable problem declarations” means specifying additional constraints together with the original formulation. **A**, the formulations: flux coupling $v_a - k v_b \le 0$; an exclusion cut, with $J_1 = \{j : \acute{y}_j = 1\}$ and $J_0 = \{j : \acute{y}_j = 0\}$ for the excluded assignment $\acute{y}$ of 60 binaries; and a soft biomass cap $v_{bio} - s \le h$, $0 \le s \le s_{max}$, with objective $max\, c^T v - \lambda s$. **B**, maximal growth ($h^{-1}$) before (open circles; $z^\star = 0.9866$) and after (filled) each extension in STRATA and pyTFA (one solve per before/after point). The cut left the optimum unchanged and changed one of the 60 tested binary variables in each framework; each cut excluded its framework’s own previously obtained solution, using different sets of binary variables. All three added constraints remained after rebuilding the solver model (STRATA) or convert() (pyTFA).

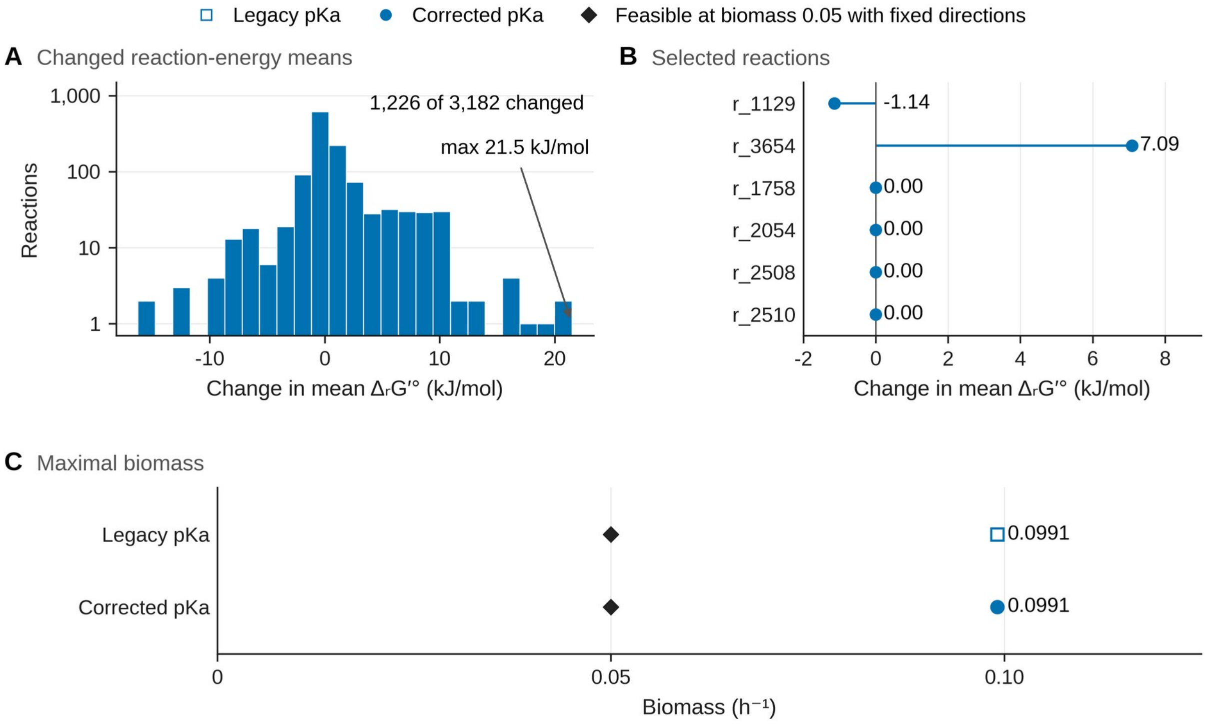


**Figure S10. Changes in STRATA’s standard transformed reaction energies traced through dependent constraints, with an unchanged solver-reported growth optimum.**

**A**, 1,226 changed reaction means among 3,182 Gibbs constraints after making STRATA’s legacy ionic-strength adjustment consistent with its declared zero-ionic-strength input convention (largest absolute shift, 21.486 kJ/mol; unchanged means omitted; logarithmic count axis). **B**, shifts for six pre-specified reactions; r_2508 and r_2510 are negative controls. **C**, the solver-reported biomass maximum is approximately 0.0991 $h^{-1}$ in both STRATA versions (open squares: legacy; filled circles: updated). Diamonds mark biomass 0.05 $h^{-1}$, where an independently checked LP with fixed reaction directions is feasible; this feasible solution does not certify the reported maximum. Uncertainty widths and other preparation fields are held fixed; dependent Gibbs bounds and deactivation constraints are regenerated. The source pKa reference conditions and the between-pipeline growth discrepancy remain unresolved.

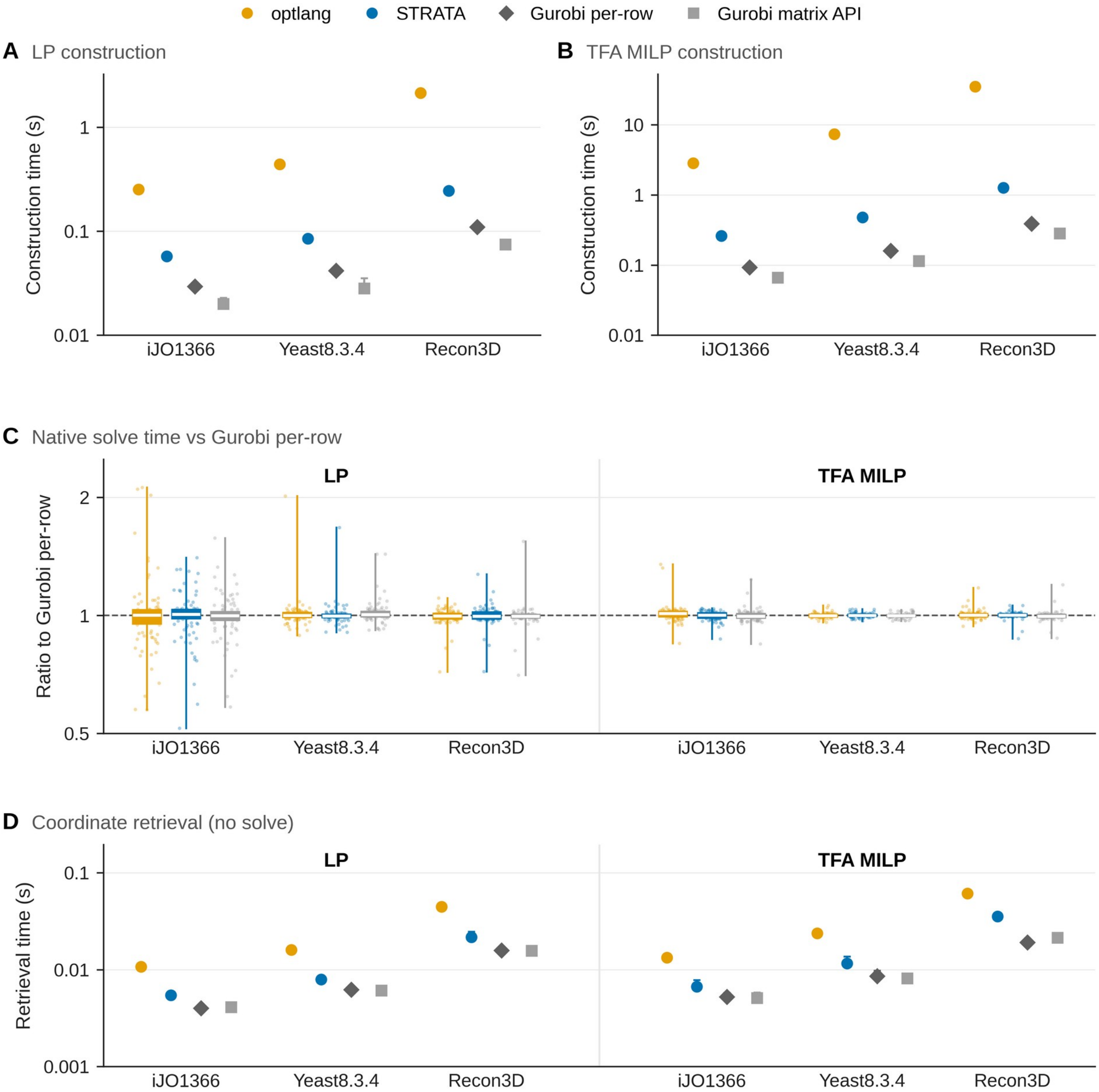


**Figure S11. Four construction routes for identical problems.**

**A**, LP construction. **B**, TFA MILP construction. **C**, Gurobi optimization time divided by direct individual-constraint time: 96 paired optimization questions per route/problem; boxes are quartiles, whiskers min–max and dots individual questions. **D**, retrieving all variable values without solving ($n = 5$). In A, B and D, points are medians and intervals min–max. Axes are logarithmic. A and B show eleven timed constructions per route after one untimed construction; C and D come from the earlier run (Section S1.2). The reported construction interval combines recreation of interface-level mathematical objects and solver model construction. It excludes startup, biological-data reading, thermodynamic preparation and the original metabolic formulation. “Native” means reported directly by the solver; all routes use Python.

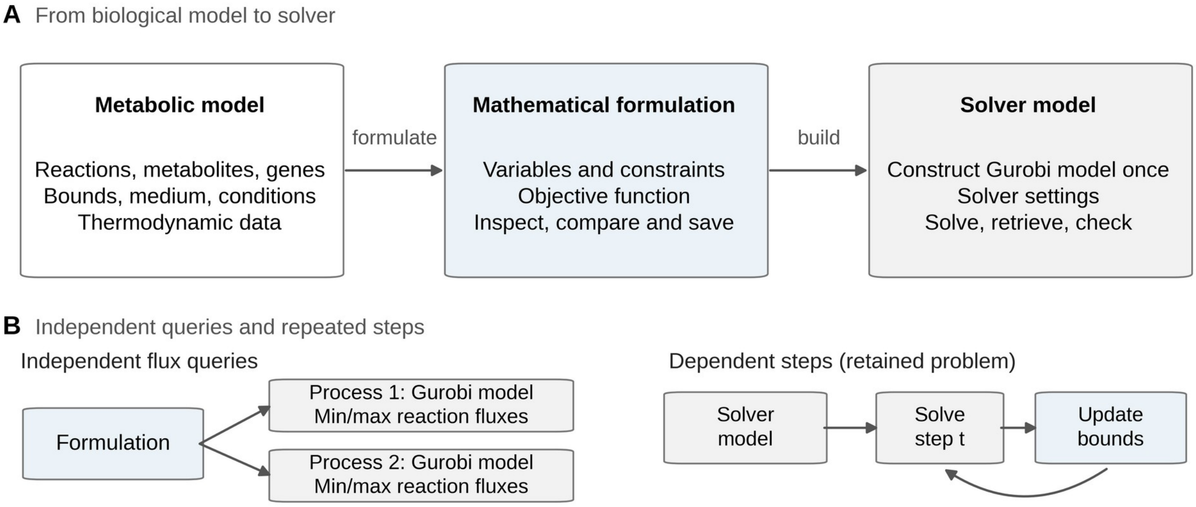


**Figure S12. The overview of how STRATA stores modeling information and runs analyses.**

**A**, the metabolic model supplies reactions, metabolites, genes, medium, bounds and thermodynamic data. The formulation specifies named variables, constraints and an objective; this mathematical problem can be inspected, compared and saved before a solver model is constructed. **B**, independent minimizations or maximizations can use separate processes, each with its own Gurobi model. Dependent steps can retain a solver model in memory and change its bounds between optimizations. These are execution choices, not a claim that either pattern is unique to STRATA.

**A** Check a proposed edit before updating a retained solver model

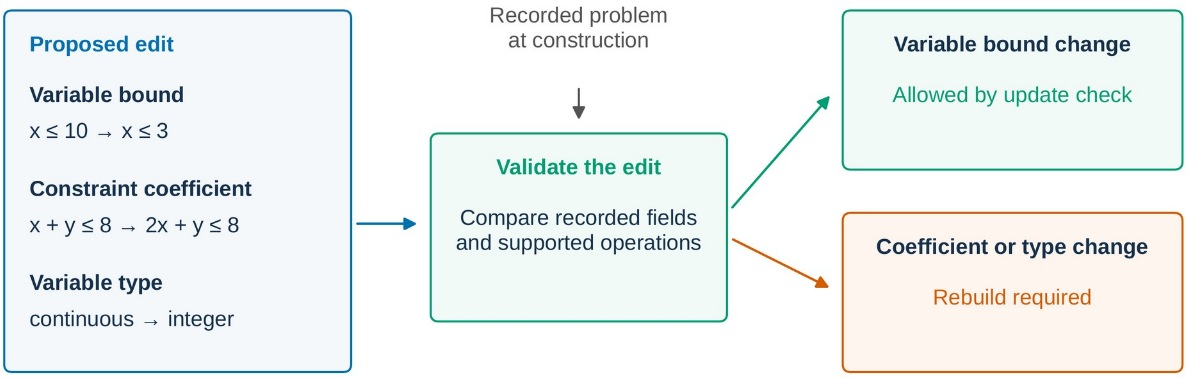


**B** Checks with deliberately changed inputs

| Check | Observed outcome |
| --- | --- |
| **Unsupported edit + valid bound change**<br>16 scenarios × 2 interfaces | **32 / 32 rejected before solver access**<br>Construction record unchanged |
| **Updates supported by each interface**<br>Variable bounds; constraint bounds; objective | **6 / 6 expected update-check outcomes**<br>4 accepted; 2 require rebuilding |
| **Requested versus effective settings**<br>1 match; 2 mismatches; 1 unreadable value | **4 / 4 expected outcomes**<br>Settings check is explicitly requested |

**Figure S13. Explicit checks for reusing a constructed solver model.**

**A**, an existing variable-bound change is supported by both solver interfaces; changing a constraint coefficient or variable type requires rebuilding. Acceptance illustrated here means that the proposed change was accepted before accessing the solver; it is not a newly solved update. **B**, controlled checks use existing three-variable test problems and the implemented update-checking and parameter-reading functions. Thirty-two cases combine an otherwise valid bound change with one of sixteen unsupported or invalid edits in each solver interface; all reject before solver access and preserve the recorded baseline. Six checks test support for variable bounds, constraint bounds and linear objectives in each solver interface: Gurobi accepts all three, CPLEX variable bounds only. Four parameter-readback cases comprise one match, two deliberate mismatches and one unreadable required value; readback requires an explicit helper call. No solver was initialized and no optimization was performed. These tests establish which changes are accepted or refused. They do not measure comparative user-error rates, biological correctness or automatic transfer of changes made directly to a solver.

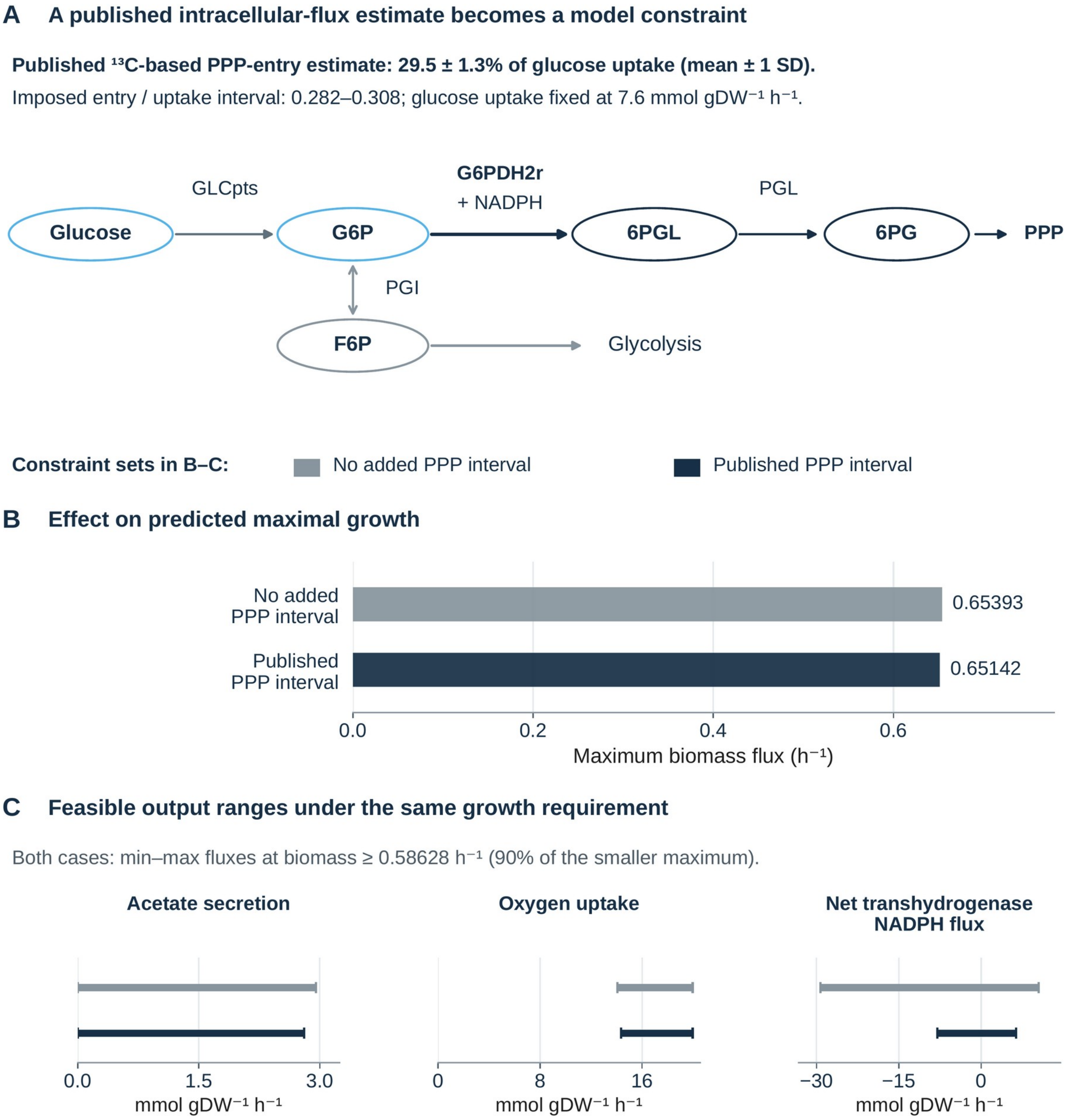


**Figure S14. A, the selected mean$\pm$one-SD oxidative PPP-entry interval from Supplementary Table II of [4] and separate published glucose-uptake mean [5] projected onto core FBA.**

**B**, maximal growth in the two constraint sets. **C**, marginal FVA ranges at the identical growth floor 0.586278 $h^{-1}$. Grey and dark ink distinguish the two constraint sets; the operation palette is not used to identify software or treatments. The normalized entry relation is equivalent to absolute PPP bounds at this fixed glucose uptake. These are conditional ranges, not confidence intervals or a validation of the experimental phenotype. Glucose-normalized entry flux is not necessarily a carbon-atom partition under recycling.

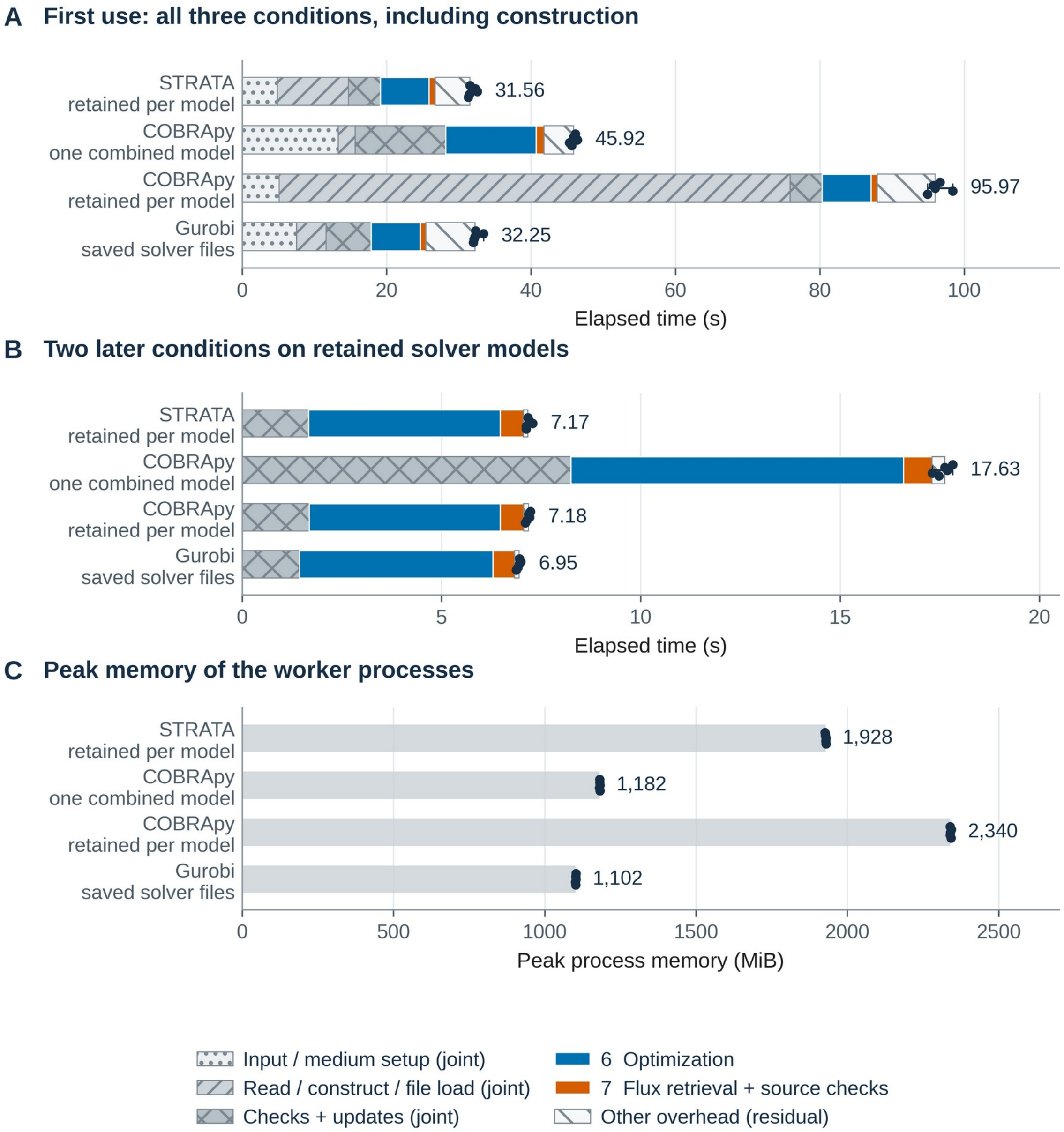


**Figure S15. A, preparation-inclusive complete first use for 100 models and three media.**

**B**, two later media, already included in A. Stacks use actual median-ranked trials; dots and whiskers show five observations and their range. Neutral hatching marks recorded joint timers; blue and vermillion retain operations 6 and 7. The update/check group also includes answer handling. **C**, peak process memory; sequential preparation and analysis use their larger process peak, not a sum. This five-repeat comparison did not include a STRATA combined-model strategy and is reported separately from the four-strategy comparison in main-text Figure 3 and Figure S19.

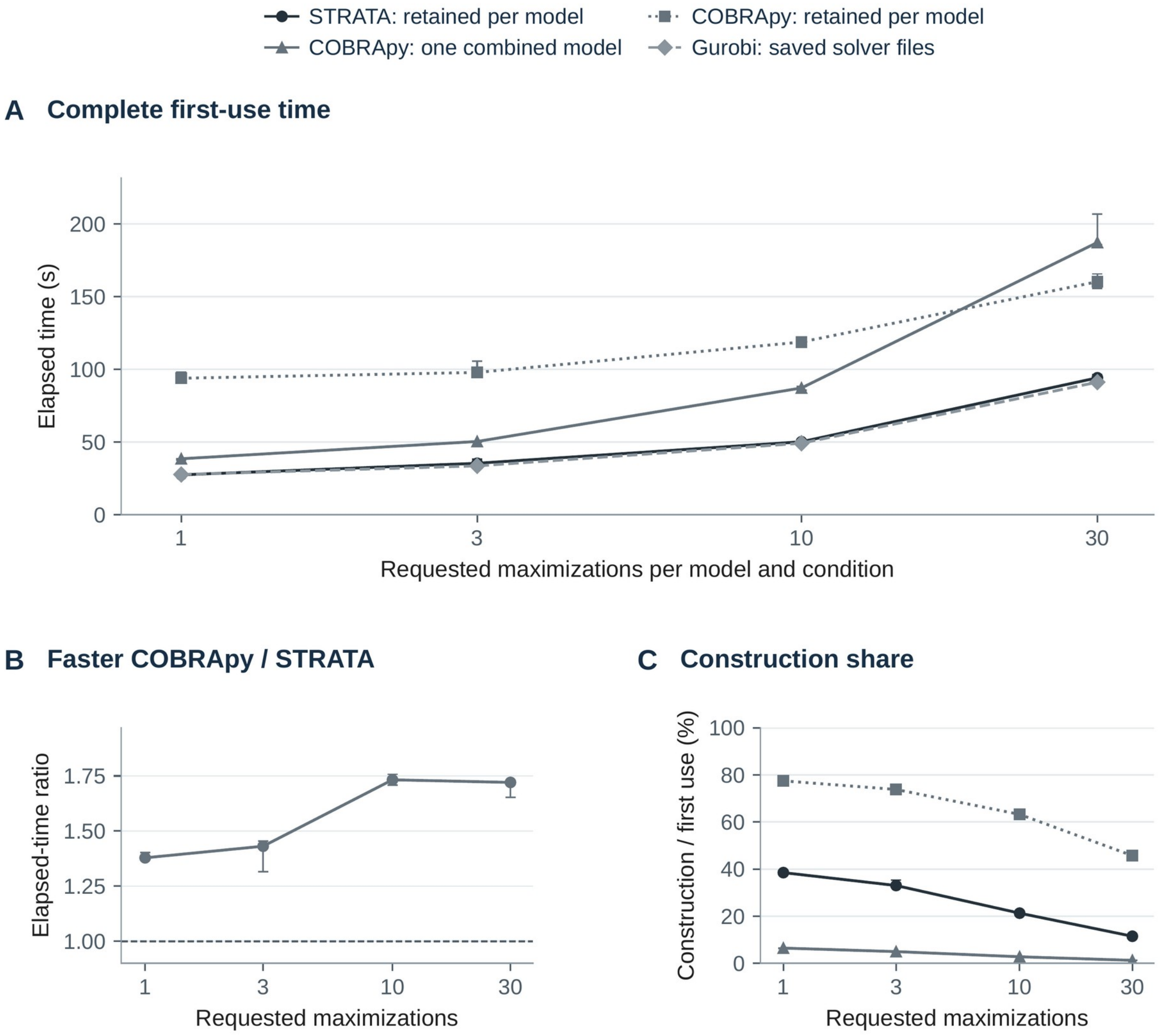


**Figure S16. A, preparation-inclusive first use; saved-solver-file values explicitly sum separately measured times for preparation and analysis.**

**B**, paired ratios of the faster historical COBRApy strategy to STRATA retained models. **C**, recorded construction share. Points are medians and whiskers observed min–max ranges over three technical blocks. This separate experiment comprised 48 analysis runs and did not include a STRATA combined-model strategy. Its results are not pooled with the four-strategy comparison in main-text Figure 3 and Figure S19. Across the tested counts, STRATA saved 11.05–66.08 s relative to the faster tested historical COBRApy strategy.

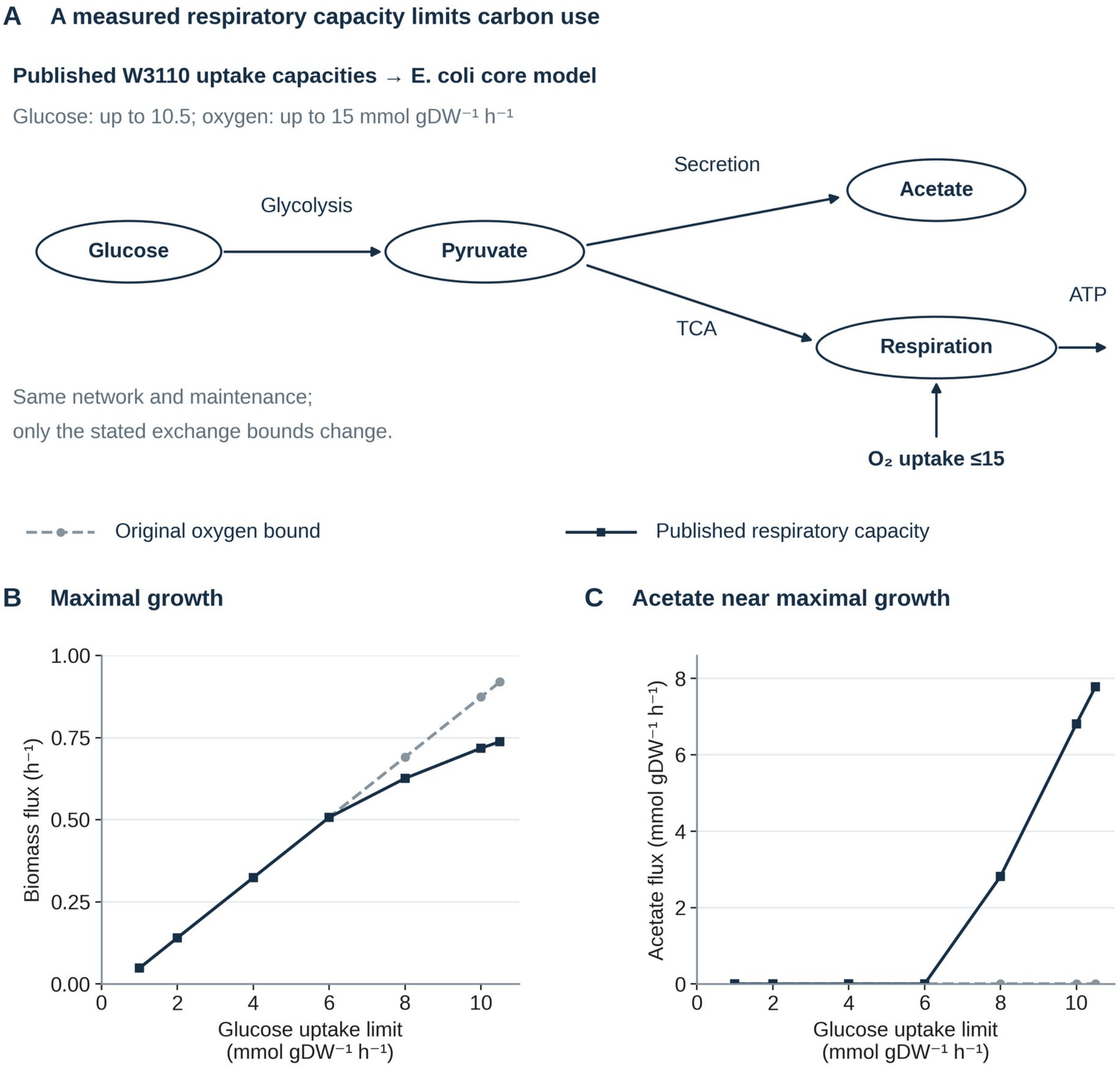


**Figure S17. A respiratory-capacity constraint changes the glucose response.**

**A**, published W3110 capacities transferred to the core model [6]; only the stated exchange bounds change. gDW, grams of cell dry weight; TCA, tricarboxylic acid cycle. **B**, maximal growth at all feasible prespecified glucose limits. **C**, acetate min–max ranges with growth within $10^{-7}\,h^{-1}$ of each case’s own maximum. Shading shows the minimum and maximum acetate secretion found by FVA at each condition, without requiring other fluxes to take fixed values. Connecting lines and range midpoints are visual guides, not unique flux predictions or confidence intervals. Neither zero-glucose case admits a feasible solution, so no finite value is plotted. At a common lower growth requirement, both permit zero acetate. The grid brackets, rather than locates, the onset of the acetate response. Core-model biomass and maintenance are retained.

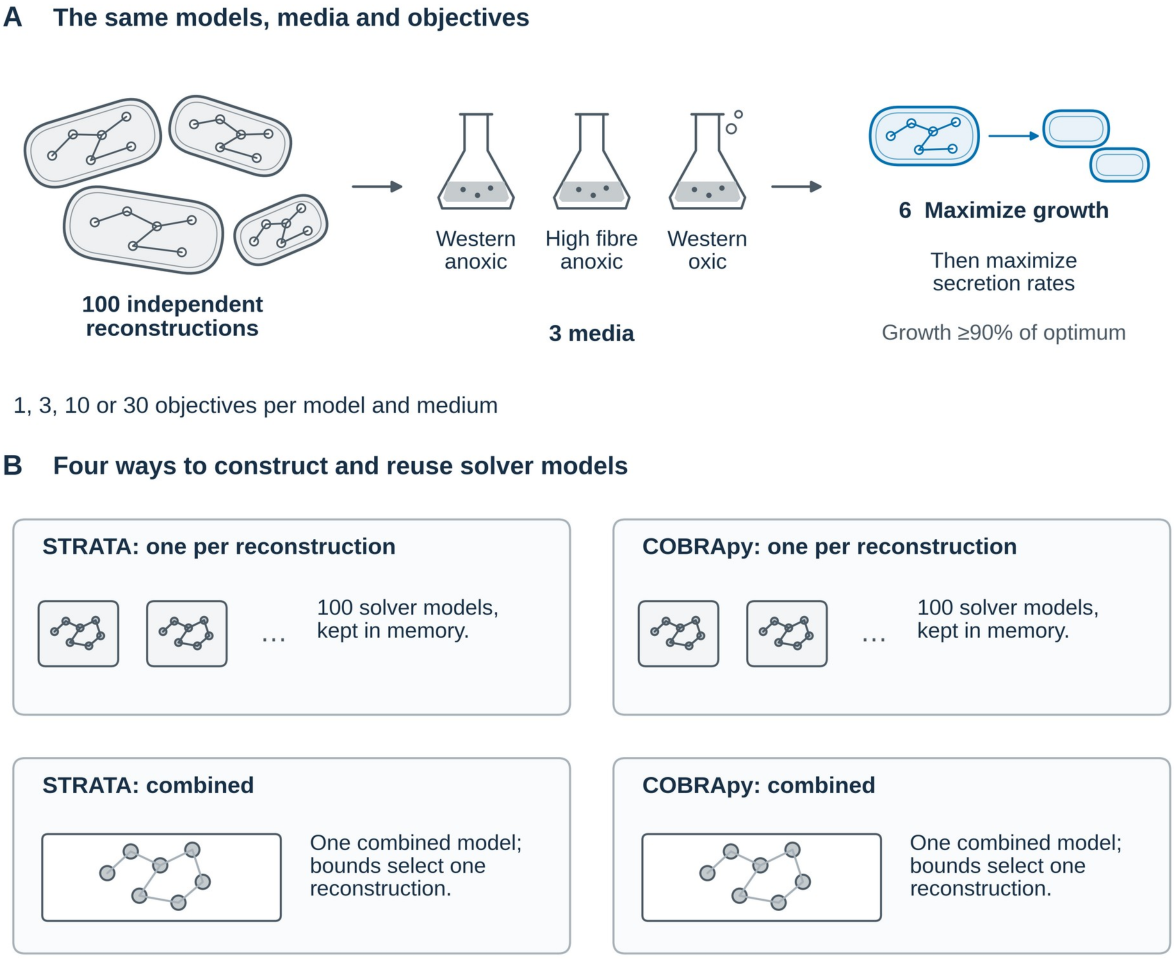


**Figure S18. Cohort questions and four construction/reuse strategies.**

**A**, 100 AGORA2 reconstructions are analyzed independently in three media. Each condition maximizes growth, then selected secretion rates while requiring at least 90% of maximal growth, with the stated numerical allowance. Requested counts 1, 3, 10 and 30 include growth; missing exchanges, non-growth skips and reuse of identical-input answers follow the same rules in every strategy. Blue denotes optimization 6. **B**, both frameworks either keep one solver model per reconstruction in memory or use one combined model whose reaction bounds select one reconstruction at a time. This is a computational reuse strategy, not an interacting microbial community. Three repetitions of four strategies at four requested counts give 48 complete runs, separate from earlier experiments.

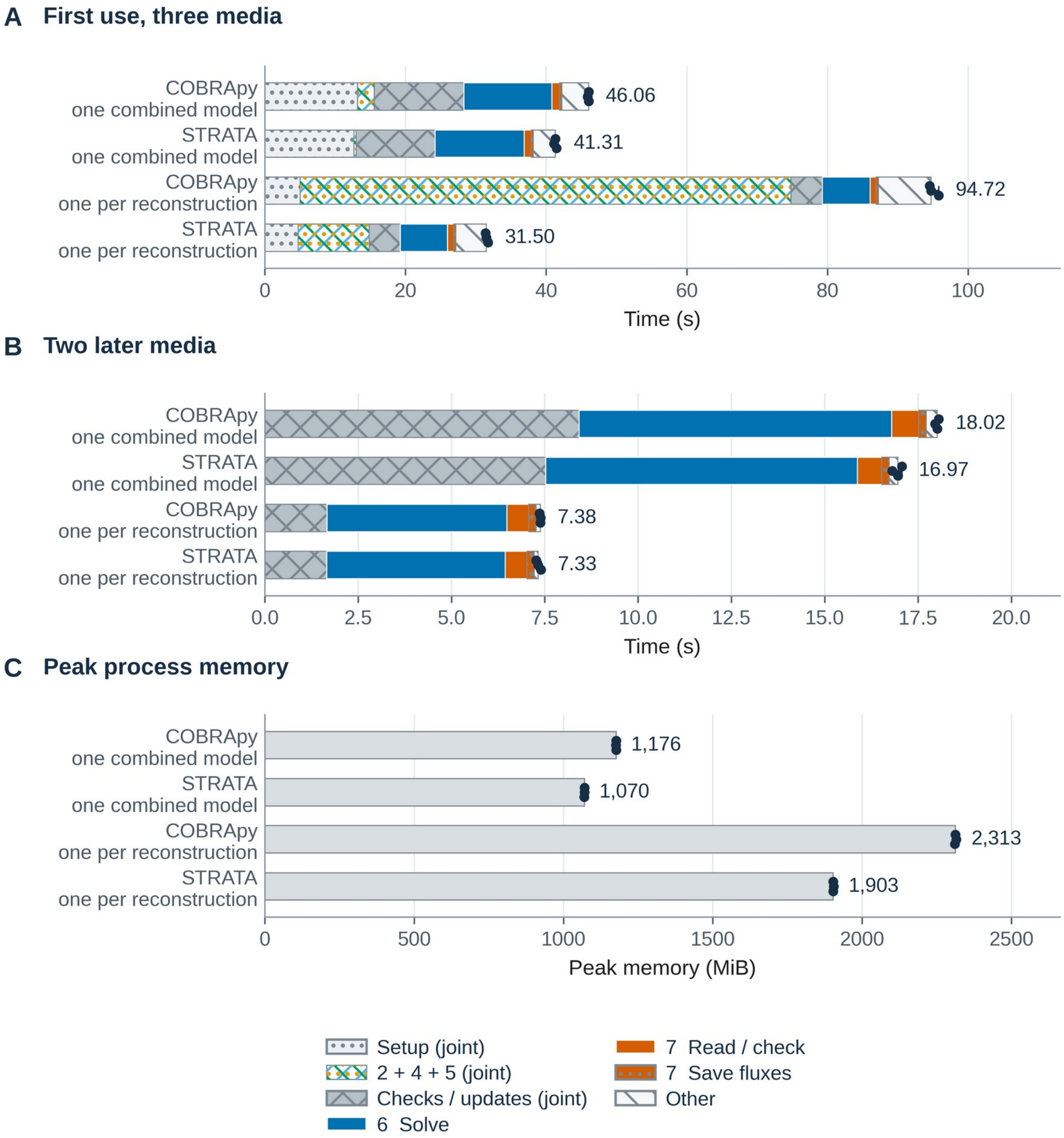


**Figure S19. Operation times and memory for the four cohort strategies.**

**A**, complete analysis. **B**, second and third media, included in A. Stacks use the actual repetition with median total; dots and whiskers show three repetitions and their range. Light-blue, green and orange hatching marks joint reading 2, formulation 4 and construction 5, not separate fractions. Blue: optimization 6; vermillion: flux retrieval, checking and saving 7. Other joint intervals cover setup or checks/updates; “Other” is elapsed time not separately recorded. **C**, peak process memory (MiB), separate from time. Each framework uses one solver model per reconstruction, kept in memory, or one combined model.
